# Repeat Element Dysregulation Induces CD8^+^ T cell Dysfunctional States in Cancer

**DOI:** 10.64898/2026.11.30.770186

**Authors:** Emily L. Ashkin, Katarina Ondrejkova, Rithika Mailcore, Cole Nawrocki, Michael Raabe, Alice Dejoux, Ching Ngar Wong, Amaya Pankaj, Bidish K. Patel, Ranjan Maskey, Julia A. Belk, Linda Nieman, Avanish Mishra, Giulia Escobar, Benjamin D. Greenbaum, Marcela V. Maus, Martin J. Aryee, Lloyd Bod, David T. Ting

**Affiliations:** Krantz Family Center for Cancer Research, Mass General Brigham Cancer Institute, Harvard Medical School, Charlestown, MA, 02129, USA; Department of Medicine II, University Hospital, LMU Munich, Munich, Germany; Broad Institute of Harvard and MIT, Cambridge, MA, 02142, USA; Department of Pathology, Stanford University School of Medicine, Stanford, CA, USA; Memorial Sloan Kettering Cancer Center, New York, NY, USA; Department of Data Science, Dana-Farber Cancer Institute, Boston, MA, 02115, USA

## Abstract

Repetitive elements, nucleotide sequences that make up more than half of the human genome, are transcriptionally reactivated in cancer, producing repeat RNAs that trigger viral mimicry and reshape tumor cells and their microenvironment (TME). Although repeat RNAs have been linked to distinct innate immune infiltrates, their impact on T cells remains undefined. Here, using single-cell spatial molecular imaging of 30 primary pancreatic ductal adenocarcinomas (PDAC) and 15 primary colorectal cancer (CRC) tumors, together with reanalysis of published long-read sequencing of melanoma, we found that high repeat RNA expression marks CD8⁺ T cells in a dysfunctional, exhaustion-like state across cancer types. Introducing synthetic double-stranded repeat RNAs, but not control dsRNA, into primary CD8⁺ T cells were sufficient to drive this state, increasing inhibitory receptor (IR) expression and suppressing effector cytokine production. We identified that individual repeat subclasses such as LINE1, Alu, HSATII, and HERVK, could engaged distinct transcriptional programs that converged on a shared dysfunctional phenotype. Additionally, repeat RNA transfection impaired B7-H3-specific CD8^+^ CAR T cell-mediated killing of patient-derived PDAC cell lines. Both the dysfunctional state and the CAR T cell killing defect were rescued with the nucleotide reverse transcriptase inhibitor tenofovir disoproxil fumarate (TDF), implicating reverse transcription intermediates rather than innate dsRNA sensing. Altogether, these findings identify repeat element dysregulation as a potential driver of CD8^+^ T cell dysfunction in tumors and nominate reverse transcription as a therapeutic target to restore anti-tumor immunity.

## INTRODUCTION

Repetitive elements comprise nearly half of the human genome, shape transcriptional landscapes, and induce “viral mimicry” immune responses, especially in disease contexts such as cancer (*1–11*). Our prior work has demonstrated distinct repeat RNA subclass expression patterns that correlate with different tumor cell intrinsic states and tumor immune microenvironments (*12,13*). Specifically, the pericentromeric human satellite II (HSATII) repeat and HERVH have been observed to correlate with an immunosuppressive TME in ovarian and colorectal cancers (*8,14–17*), while HERVK and Alu elements have been shown to be associated with anti-tumor immune responses (*18–20*). We have previously demonstrated spatial and functional evidence of the repeat RNA-driven cellular changes in cancer cells and the surrounding microenvironment; specifically, the “viral mimicry” of repeat elements in cancer associated fibroblasts, endothelial cells, and innate immune cells (*12,16*). Although repeat-driven viral mimicry is generally regarded as immunostimulatory and indeed underlies epigenetic therapies that reactivate endogenous retroviruses to provoke anti-tumor immunity (*2,3,21*), whether and how repeat RNA acts within CD8⁺ T cells, the principal effectors of tumor killing, has not been examined.

Here, we present for the first time the spatial and single-cell transcriptomic distributions of major subclasses of repeat elements in CD8^+^ T cells in pancreatic ductal adenocarcinoma (PDAC), colorectal carcinoma (CRC), and melanoma. In tumors, chronic antigenic stimulation drives CD8⁺ T cells into a dysfunctional, exhausted state marked by sustained inhibitory receptor expression and loss of effector function, a central barrier to checkpoint blockade and CAR T cell therapies (*22–24*). Unexpectedly, we provide functional evidence that, rather than enhancing T cell activity, repeat RNAs promote a dysfunctional, exhaustion-like state in primary CD8⁺ T cells and identify divergent transcriptional programs across repeat RNA subclasses that ultimately converge on a shared dysfunctional state. Additionally, elevated repeat RNA impairs the efficacy of B7-H3-specific CD8^+^ chimeric antigen receptor (CAR) T cell–mediated killing of patient-derived PDAC cell lines. Both dysfunctional state and ineffective CD8^+^ CAR T cell-mediated killing can be reversed with a nucleotide reverse transcriptase inhibitor tenofovir disoproxil fumarate (TDF), supporting the potential role of reverse transcription, rather than innate dsRNA sensing, of repeat elements in shaping the CD8^+^ T cell landscape in the TME. Altogether, our data indicate that abundant expression of repeat elements contributes to suppression of anti-tumor immune response in the TME by promoting a CD8^+^ T cell dysfunctional and exhaustion-like state.

## RESULTS

### Repetitive element expression is prominent in CD8⁺ T cells among tumor lymphocytes

To provide a comprehensive landscape of spatial differences between repeat and coding RNAs at the single-cell level, we employed the Bruker CosMx spatial molecular imager (SMI) platform. Spatially resolved single-cell transcriptomic data were collected from resected 1) human pancreatic ductal adenocarcinoma (PDAC) primary tumors from 30 patients; 2) human colorectal cancer (CRC) primary tumors from 15 patients (Fig. 1A, and fig. S1, A and B; tables S1-3). We used either a 1,000-plex or a 6,000-plex RNA panel with custom repeat RNA probes against long interspersed nuclear element 1 (LINE1) retrotransposon open reading frame 1 (ORF1) and open reading frame 2 (ORF2), Human Satellite II (HSATII), and two human endogenous retroviruses (HERV; HERVK and HERVH) to visualize individual repeat RNA molecules *in situ* (fig. S1, A and B; table S4). All cells were clustered by cell type, and mean log-normalized repeat RNA expression was analyzed across the three patient datasets for lymphoid, innate, and stromal cell compartments (Fig. 1B, and fig. S1C; table S5). Across patient datasets, innate and stromal cells highly expressed repeat RNAs *LINE1-ORF1, HSATII,* and *LINE1-ORF2* and lowly expressed *HERVK* and *HERVH* (Fig. 1B, and fig. S1C; table S5). The lymphoid compartment presented more variation in repeat RNA expression, with CD8^+^ T cells expressing increased mean log-normalized expression, compared to CD4^+^ T cells and B cells having lower expression, across all repeat RNAs and patient datasets (Fig. 1B, and fig. S1C; table S5). A total of 405,129 cells (11 clusters), imaged across 16 high-quality cores from 2 TMAs, were identified to provide CRC spatial coordinates and 3,474 CD8^+^ T cells were characterized (fig. S1A; table S1). A total of 470,671 cells (14 clusters), imaged across 32 high-quality cores from 8 TMAs, were identified to provide PDAC spatial coordinates and 7,153 CD8^+^ T cells were characterized (fig. S1B).

**Figure 1.**
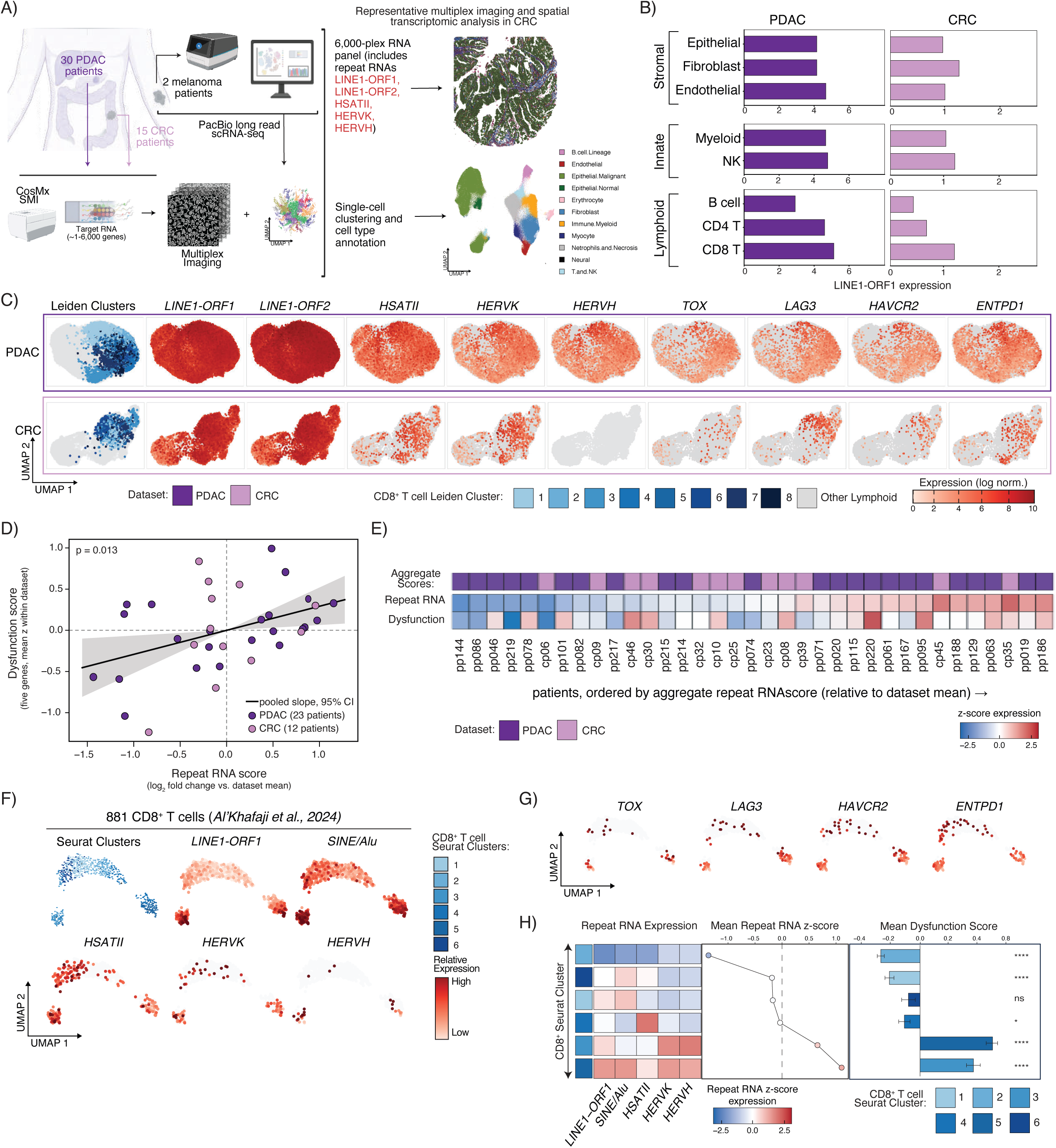
Repetitive element expression correlates with CD8^+^ T cell dysfunction state across multiple cancers and datasets. **A)** Schematic of CosMx SMI (PDAC from You *et al.*, 2024 and CRC) and PacBio long-read scRNA-seq (melanoma; MAS-ISO-seq dataset (dbGAP: phs003200.v1.p1)) analyses based on repetitive element expression across multiple cancer types and patient dataset. Representative multiplex imaging in PDAC shows custom repeat RNA probes were combined with 1-6000 plex RNA panel. **B)** Log normalized mean expression of *LINE1-ORF1* across major cell types in each cancer patient cohort. **C)** Uniform manifold approximation and projection (UMAP) plot shows Leiden cell clusters of CD8^+^ T cells within lymphoid compartment of PDAC and CRC cancer cohorts by CosMx SMI. Repeat RNA expression and selected T cell genes. **D)** Patient-level association between CD8^+^ T cell repeat RNA and the five-gene dysfunction signature in PDAC (n = 23 patients) and CRC (n = 12 patients). CD8^+^ T cells were summed into one pseudobulk per patient. Repeat content (Repeat RNA score) is the total of the five repeat probes (*LINE1-ORF1, LINE1-ORF2, HSATII, HERVK, HERVH*), as log_2_ CPM. The dysfunction score is the mean, across *TOX, PDCD1, LAG3, ENTPD1* and *TIGIT*, of each gene’s log_2_ CPM z-scored within dataset; both measures use TMM-normalized library sizes. Dysfunction score against repeat RNA content, each relative to its dataset mean. Line and band, slope and 95% confidence interval from a linear model with dataset as a covariate: +0.29 z per doubling of repeat content (95% CI 0.06–0.52), P = 0.013 (patient-permutation P = 0.006, fig. S2B; random-gene control P = 0.035, fig. S2C). **E)** Expression of the five genes per patient (z within dataset), below rows for dataset, repeat content and the dysfunction score; patients from both datasets ordered by repeat content relative to their dataset mean. Leaving out any single patient kept the slope positive (largest p = 0.042), and the slopes of the two datasets did not differ detectably (P = 0.74). **F)** UMAP plots depicting mixed CD8^+^ T cells from the public long-read scRNA-seq dataset of 2 melanoma patients. Leiden clusters and feature plots of repeat RNAs: *LINE1-ORF1, SINE/Alu, HSATII, HERVK,* and *HERVH*. **G)** UMAP feature plots for markers of CD8^+^ T cell dysfunction: *TOX, LAG3, HAVCR2, ENTPD1*. **H)** Integrated analysis of repeat RNA expression and T cell dysfunction across Seurat-defined CD8⁺ T cell clusters. Mean dysfunction score for each Seurat cluster was compared against all other clusters using a two-sided Wilcoxon rank-sum test and p-values adjusted for multiple comparisons using the Benjamini-Hochberg false discovery rate (FDR) method. Statistical significance is indicated by asterisks (ns, not significant; **FDR < 0.01; ***FDR < 0.001; ****FDR < 0.0001).

### Repetitive element expression correlates with CD8^+^ T cell exhaustion-like states across cancers

Having found repeat RNA to be prominent in CD8⁺ T cells, we next asked whether repeat RNA abundance tracked with their functional state. We performed Leiden clustering of tumor-infiltrating adaptive lymphocytes (CD8⁺ T cells, CD4⁺ T cells, and B cells) independently within each cancer dataset and subsequently integrated the results to identify eight consensus CD8⁺ T cell clusters across cancer types, revealing substantial heterogeneity in repeat RNA abundance (Fig. 1C and table S5). Notably, the clusters richest in repeat RNA subclasses (*LINE1-ORF1, LINE1-ORF2, HSATII, HERVK,* and *HERVH*), also exhibited higher canonical markers of CD8^+^ T cell dysfunction including *TOX, LAG3, HAVCR2,* and *ENTPD1* (Fig. 1C). Together, these data link repeat RNA accumulation to a dysfunctional CD8⁺ T cell program in the TME.

To further evaluate and quantify this relationship, we analyzed patient-level repeat RNA abundance and dysfunction-associated gene expression in CD8⁺ T cells from PDAC and CRC tumors. We observed a significant positive association between aggregate repeat RNA expression and a five-gene dysfunction signature comprising *TOX, PDCD1, LAG3, ENTPD1,* and *TIGIT* (Fig. 1D; table S6 and S7). Patients with elevated repeat RNA expression relative to their respective dataset means generally exhibited higher dysfunction scores, supporting a relationship between repeat RNA abundance and altered CD8⁺ T-cell states across distinct tumor types. Visualization of patient-level repeat RNA and dysfunction scores further illustrated this relationship, revealing heterogeneous expression patterns across individuals (Fig. 1E).

Patients were ordered by repeat RNA abundance relative to their respective dataset means, revealing heterogeneous but coordinated changes in repeat RNA expression and dysfunction-associated transcriptional programs (Fig. 1E and fig. S2A). Leave-one-patient-out analyses demonstrated that the positive association was not driven by any single individual, as the regression slope remained positive following the exclusion of each patient (maximum P = 0.042). Furthermore, the association did not differ significantly between the three datasets (P = 0.74). To assess statistical robustness, we performed 10,000 permutations in which repeat RNA scores were randomly reassigned among patients within each dataset. The observed association was significantly stronger than expected under the permutation null distribution (two-sided permutation P = 0.006; fig. S2B). We additionally evaluated whether the observed relationship was specific to the selected dysfunction-associated genes by generating 10,000 random five-gene signatures from 351 expressed genes. The observed regression slope exceeded that of most randomly generated signatures (one-sided P = 0.035; fig. S2C). Together, these analyses demonstrate a reproducible positive association between repeat RNA abundance and CD8⁺ T cell dysfunction-associated transcriptional programs, suggesting that elevated repeat RNA expression may be linked to altered T cell states within the tumor microenvironment.

A limitation of imaging-based spatial transcriptomics is that cell segmentation can misassign transcripts from adjacent cells, so some repeat RNA attributed to CD8⁺ T cells may reflect spillover from the repeat-rich tumor and stromal cells surrounding them. To test the association with an orthogonal approach free of segmentation, we reanalyzed published long-read single-cell RNA sequencing of human melanoma CD8⁺ Tumor infiltrating lymphocytes (TILs) (*25*). Unsupervised clustering identified six transcriptionally distinct CD8⁺ T cell populations, which exhibited heterogeneous expression of repeat RNA subclasses, including *LINE1-ORF1, SINE/Alu, HSATII, HERVK,* and *HERVH* (Fig. 1F; table S8-10). Visualization of repeat RNA expression across the UMAP revealed distinct patterns of repeat RNA distribution, with *LINE1-ORF1* and *SINE/Alu* exhibiting relatively widespread expression, whereas *HSATII, HERVK,* and *HERVH* displayed more restricted and heterogeneous expression patterns. As in the spatial datasets, aggregate repeat RNA expression tracked with the CD8⁺ T cell dysfunction signature (Fig. 1, G and H): Clusters 5 and 6 carried the highest repeat RNA and the highest dysfunction scores, while repeat RNA-low clusters scored lowest. Interestingly, individual repeat RNA subclasses contributed differently to this relationship, with *HERVK* and *HERVH* showing particularly elevated expression in repeat RNA-high clusters, while *LINE1-ORF1, SINE/Alu,* and *HSATII* displayed more variable expression patterns across clusters (Fig. 1H and table S11) (^26^). Collectively, these findings extend our observations from CosMx spatial transcriptomics analyses of pancreatic and colorectal tumors to an independent melanoma single-cell dataset, further supporting an association between elevated repeat RNA expression and transcriptional programs characteristic of CD8⁺ T cell dysfunction across multiple cancer types. Together, across distinct modalities and cancer types, repeat RNA abundance consistently tracked with CD8⁺ T cell dysfunction, pointing to a conserved relationship in the TME.

### Exhaustion driven by chronic T cell stimulation is accompanied by repeat RNA accumulation in vitro

To test whether exhaustion itself alters repeat RNA, we established an *in vitro* model of CD8^+^ T cell exhaustion. Adapting previously described approaches (^27–29^), we stimulated primary human CD8^+^ T cells with anti-CD3/CD28 antibodies to crosslink the TCR complex and co-stimulatory CD28, together with IL-2 to support expansion (^30^). Cells were stimulated once (acute) or re-stimulated every two days (chronic) (Fig. 2A) (^27^). with exhaustion markers tracked by flow cytometry on Days 1, 6, and 12 and repeat RNA measured by RT-qPCR every two days from Day 6. Chronic, but not acute, stimulation progressively drove CD8⁺ T cells into an exhaustion-like state, culminating by Day 12 in stable co-expression of IRs, most notably TIM3⁺LAG3⁺ cells (Fig. 2, B and C) (^28,31–37^).

**Figure 2.**
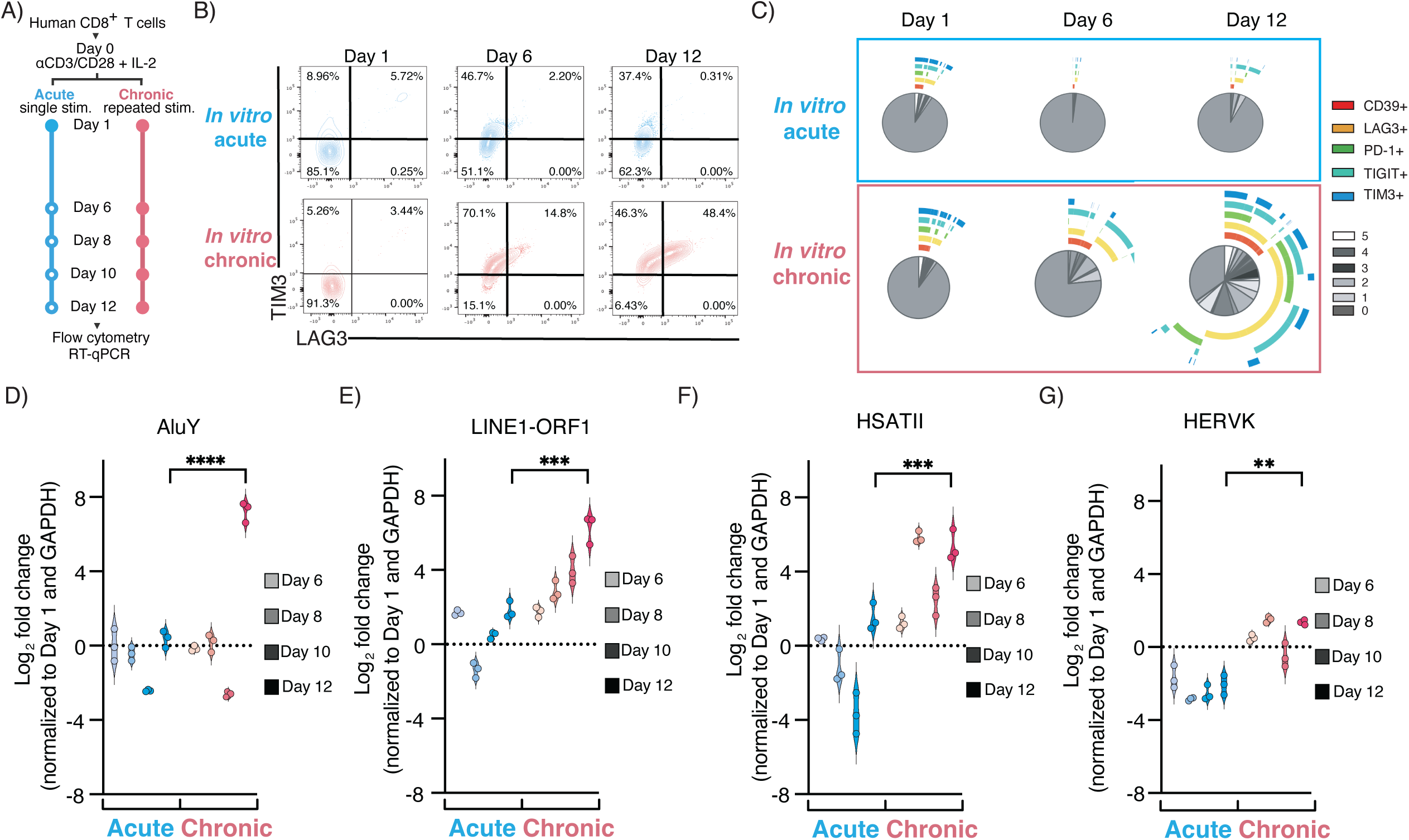
Chronic stimulation selectively increases endogenous repetitive RNA expression in primary human CD8^+^ T cells. **A)** Schematic diagram of PBMC and CD8^+^ T cell isolation from healthy human donors. Chronic stimulation was performed with persistent addition of anti-CD3/CD28 T cell activator and human IL-2 with passaging in T cell expansion medium every two days. Acute stimulation was maintained with T cell expansion medium and passaging every two days. Cells were collected for flow cytometry on Day 1, 6, and 12 and collected for RT-qPCR on Day 1, 6, 8, 10, and 12. **B)** Representative flow cytometry data of TIM3^+^LAG3^+^ *in vitro* acutely and chronically stimulated CD8^+^ T cells on Days 1, 6, and 12. **C)** SPICE analysis of inhibitory receptor (IR) co-expression. Each colored band represents a different IR, and each pie chart sector represents quantity of IR co-expressed. **D-G)** Representative log_2_ fold change of *AluY* **(D)**, *LINE1-ORF1* **(E)**, *HSATII* **(F)**, and *HERVK* **(G)** expression during acute and chronic stimulation normalized to Day 1 and *GAPDH* expression via RT-qPCR. Each dot represents 1 technical replicate (n=3 replicates), and data shown are representative of 3 independent experiments. Statistical significance determined by paired student t-test.

In parallel with the development of exhaustion, repeat RNA expression increased under chronic stimulation. By Day 12, *AluY, LINE1-ORF1, HSATII,* and *HERVK* were significantly elevated under chronic compared to acute stimulation (Fig. 2, D to G; table S12), with distinct kinetics: *LINE1-ORF1* expression gradually increases at each timepoint, whereas *AluY* augmented only by Day 12 (Fig. 2, D and E), and *HSATII* fluctuated while *HERVK* increased modestly (Fig. 2, F and G). This finding supports prior work showing dysfunctional TILs accumulate *LINE1* containing transcripts at chromatin (^38^). As expected, we observed reduced *GAPDH* expression in chronically stimulated CD8⁺ T cells, suggesting alterations in metabolic gene regulation accompanying the development of an exhaustion-like phenotype (fig. 3SA). Previous studies have demonstrated that *GAPDH* expression varies substantially with T cell activation and differentiation, while dysfunctional CD8⁺ T cells can exhibit impaired glycolytic regulation (^39,40^). However, when comparing Delta Ct normalized solely to Day 1, we observe similar trends in repeat RNA expression (fig. 3S, B-E). Together, these data show that chronic stimulation is sufficient to drive repeat RNA accumulation as CD8⁺ T cells become dysfunctional, with subclasses following distinct trajectories that may each mark a different facet of the exhaustion program.

**Figure 3.**
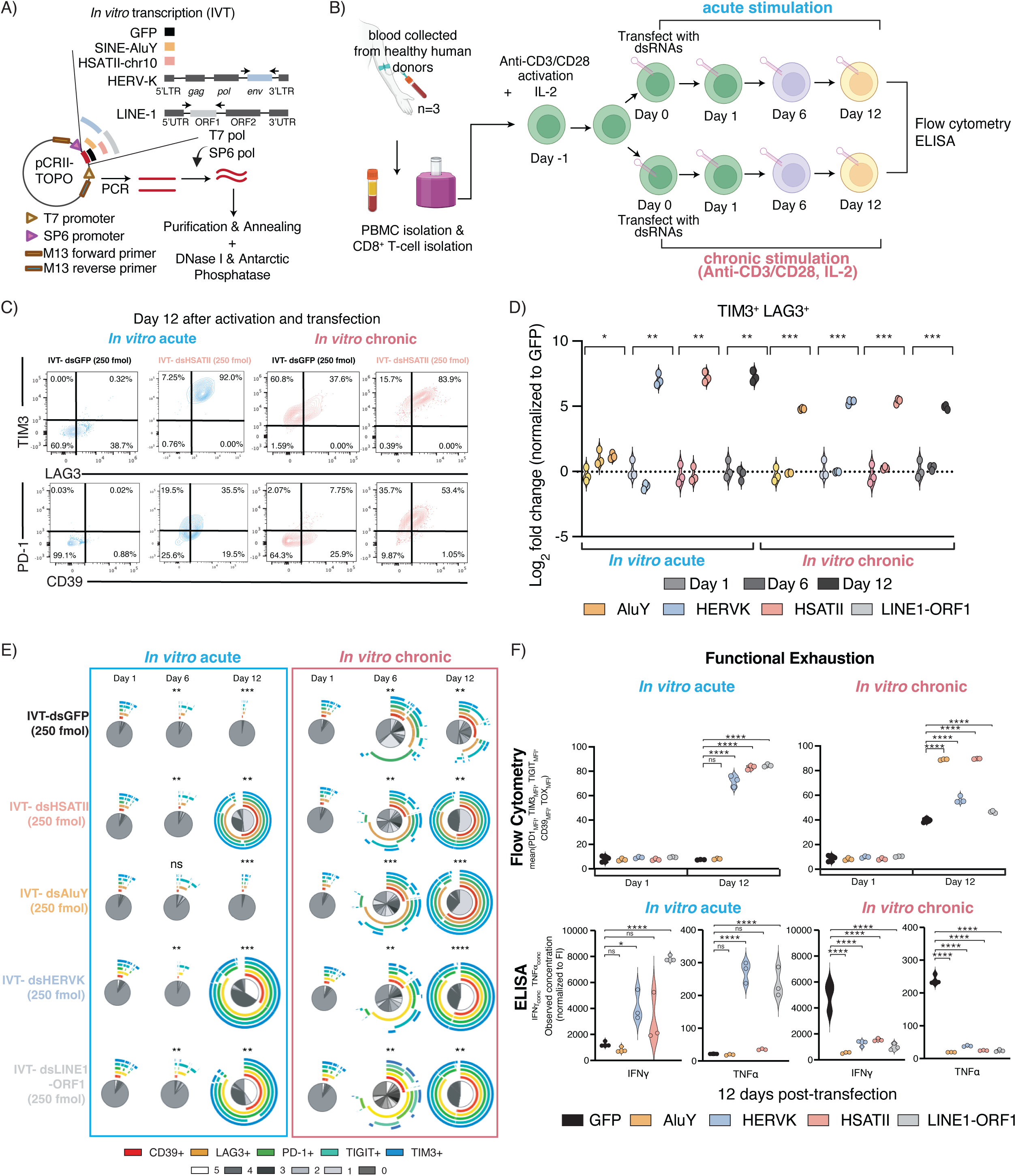
Double-stranded repeat RNAs induce an exhaustion-like phenotype in primary human CD8⁺ T cells under acute and chronic stimulation. **A)** Schematic diagram of double-stranded repetitive RNA synthesis via *in vitro* transcription (IVT). **B)** Schematic diagram of PBMC and CD8^+^ T cell isolation from healthy human donors. Activation via anti-CD3/CD28 T cell activator and human IL-2 stimulation followed by either transfection with dsRNAs of repetitive element or GFP or no transfection. Chronic stimulation was performed with persistent addition of anti-CD3/CD28 T cell activator and human IL-2 with passaging in T cell expansion medium every two days. Acute stimulation was maintained with T cell expansion medium and passaging every two days. Cells were collected for flow cytometry on Day 1, 6, and 12 and supernatant was collected for ELISA on Day 1 and 12. **C-D)** Representative flow cytometry data of TIM3^+^LAG3^+^ and PD-1^+^CD39^+^ at day 1, 6, and 12 *in vitro* acutely and chronically stimulated CD8^+^ T cells transfected by either IVT-dsGFP or IVT-dsHSATII at 250 fmol **(C)** and representative log_2_ fold change of TIM3^+^LAG3^+^ expression normalized to CD8^+^ T cells transfected by IVT-dsGFP **(D)**. Each dot represents 1 technical replicate (n=3 replicates), and data shown are representative of 3 independent experiments. Statistical significance calculated between each IVT-dsRNA for each repeat RNA and IVT-dsGFP at Day 12 by two sided one-sample t-tests against GFP-normalized reference, adjusted for multiple comparisons by Benjamini-Hochberg; ****P<0.0001, ***P<0.001, **P<0.01, *P<0.05, (ns)P>0.05. **E)** SPICE analysis of exhaustion marker coexpression by in vitro acutely and chronically stimulated CD8^+^ T cells transfected by IVT-dsRNAs for GFP, AluY, HERVK, HSATII, and LINE1-ORF1 at Day 1, 6, and 12. Each colored band represents a different IR, and each pie chart sector represents quantity of exhaustion markers co-expressed. Statistics determined with SPICE permutation test for each repeat RNA at Day 6 and 12 normalized to each repeat RNA at Day 1. ****P<0.0001, ***P<0.001, **P<0.01, *P<0.05, (ns)P>0.05. **F)** Quantification of representative flow cytometry and ELISA data where each dot represents 1 technical replicate for the calculated mean of PD-1_MFI_, TIM3_MFI_,TIGIT_MFI_,CD39_MFI_, and TOX_MFI_ and of IFNγ_conc_ and TNFα _conc_ (MFI = mean fluorescence intensity; conc = concentration normalized to fluorescence intensity). Data shown are representative of 3 independent experiments. Statistical significance calculated between each IVT-dsRNA for each repeat RNA and IVT-dsGFP at Day 12 by One-way ANOVA adjusted for multiple comparisons by Dunnet; ****P<0.0001,***P<0.001, **P<0.01, *P<0.05, (ns)P>0.05.

### Synthetic double-stranded repeat RNAs are sufficient to drive CD8^+^ T cell dysfunction

To test whether repeat RNA is itself sufficient to drive CD8^+^ T cell dysfunction, we generated synthetic double-stranded repeat RNAs (dsRNAs) by *in vitro* transcription (IVT) of *HERVK, LINE1-ORF1, HSATII,* and *AluY,* with ds*GFP* as a control (Fig. 3A, and fig. S4A) (^41^). CD8^+^ T cells were combined from 3 healthy donor PBMCs and for each condition, 3 separate biological replicates were performed. CD8^+^ T cells were transfected 24 hours after activation and carried through acute or chronic stimulation for 12 days (Fig. 3B). Transfection was confirmed with an AF488-tagged *HSATII* dsRNA, though delivery was modest (fig. S4, B-C). Although approximately 90% of repeat RNA-transfected cells exhibited a dysfunction-associated phenotype under acute stimulation, AF488-based transfection measurements indicated approximately 30% delivery efficiency. This discrepancy may reflect limitations of fluorescence-based RNA delivery measurements and the persistence of exhaustion-associated epigenetic programs following their establishment (^29,42,43^). By Day 12, ds*HSATII*, ds*HERVK*, and ds*LINE1-ORF1* increased both TIM3⁺LAG3⁺ and PD-1⁺CD39⁺ double-positive cells relative to ds*GFP* (Fig. 3C), with the TIM3⁺LAG3⁺ frequency rising roughly 5-fold under both acute and chronic stimulation (Fig. 3D), whereas ds*AluY* produced this effect only under chronic stimulation (Fig. 3D, and fig. S4D). No differences were seen at Days 1 or 6 (Fig. 3D), indicating repeat RNA shapes the endpoint of differentiation rather than the early response. That so clear a phenotype emerged despite low transfection efficiency suggests the true effect of repeat RNA is likely underestimated.

Exhausted CD8^+^ T cells are defined by two hallmark features that distinguish them from naïve, effector, and memory cells: sustained expression of IRs and reduced production of effector cytokines (^28,31–37^). We therefore tracked both, beginning with five IRs (CD39, PD-1, LAG3, TIM3, and TIGIT) measured at Days 1, 6, and 12 under acute and chronic stimulation conditions.

Under chronic stimulation, IR expression increased from Day 1 to Day 6 across both repeat RNA- and GFP-transfected CD8^+^ T cells (Fig. 3E, and fig. S5A). By Day 12, however, only repeat RNA-transfected cells exhibited significantly higher and sustained IR expression, while dsGFP cells plateaued at Day 6 levels. The more striking effect appeared under acute stimulation: IR expression remained low at Days 1 and 6 in both repeat RNA- and GFP-transfected cells, yet by Day 12, ds*HSATII, dsHERVK,* or *dsLINE1-ORF1* were each sufficient to drive a significant increase in IR expression without any repeat restimulation (Fig. 3E, and fig. S5A; table S13). Notably, ds*AluY* again failed to raise IRs under acute condition, reinforcing that individual repeat subclasses impose distinct effects on the trajectory to dysfunction.

Having found that repeat RNA sustains IR expression, we turned to the second hallmark of exhaustion, effector cytokine production, measuring secreted cytokines at Days 1 and 12. We summarized IR expression as an aggregate score (the mean fluorescence intensity (MFI) of the five IRs; Fig. 3F) and, separately, quantified individual effector cytokine concentrations (Fig3F and fig. S6). Under acute stimulation, repeat RNA enhanced the effector response: *HERVK* and *LINE1-ORF1* drove the largest increases in IFNγ, TNFα, IL-5, and IL-8 relative to ds*GFP*, alongside elevated IL-10 (Fig. S6, B to E; table S14). Under chronic stimulation the opposite occurred, IFNγ and TNFα fell across all repeat RNA classes relative to ds*GFP*, and IL-5, IL-8, and IL-10 were similarly reduced, while GM-CSF remained elevated, pointing to selective remodeling of the secretome rather than a global collapse of cytokine production (Fig. S6A). The functional consequences of repeat RNA therefore hinge on stimulation history, with amplified effector response after acute stimulation, but a loss of canonical effector cytokines following persistent stimulation. Because IR expression was elevated in both settings, these data support a model in which repeat RNA redirects the CD8^+^ T cell activation trajectory, promoting progressive dysfunction during sustained stimulation.

### Repeat RNA subclasses drive distinct transcriptional programs that converge on CD8^+^ T cell dysfunction

To define the transcriptional programs induced by repeat RNA exposure during CD8^+^ T cell dysfunction, primary human CD8^+^ T cells from healthy donors were transfected with dsRNAs corresponding to *AluY, HERVK, HSATII, LINE1-ORF1*, or *GFP* and cultured under acute or chronic stimulation conditions (Fig. 4A, and fig. S7, A and B; table S15). Importantly, repeat RNAs were transfected only once at Day 0 in both conditions, allowing us to determine how a single repeat RNA exposure interacts with distinct subsequent stimulation environments. Live cells were sorted and collected at Days 1, 6, and 12 for bulk RNA sequencing (fig. S7, A and B). Principal component analysis demonstrated separation of transcriptional profiles according to repeat RNA condition and stimulation paradigm across the time course, with increasingly distinct transcriptional states apparent at later time points for chronically stimulated cells (Fig. 4A, and fig. S7B).

**Figure 4.**
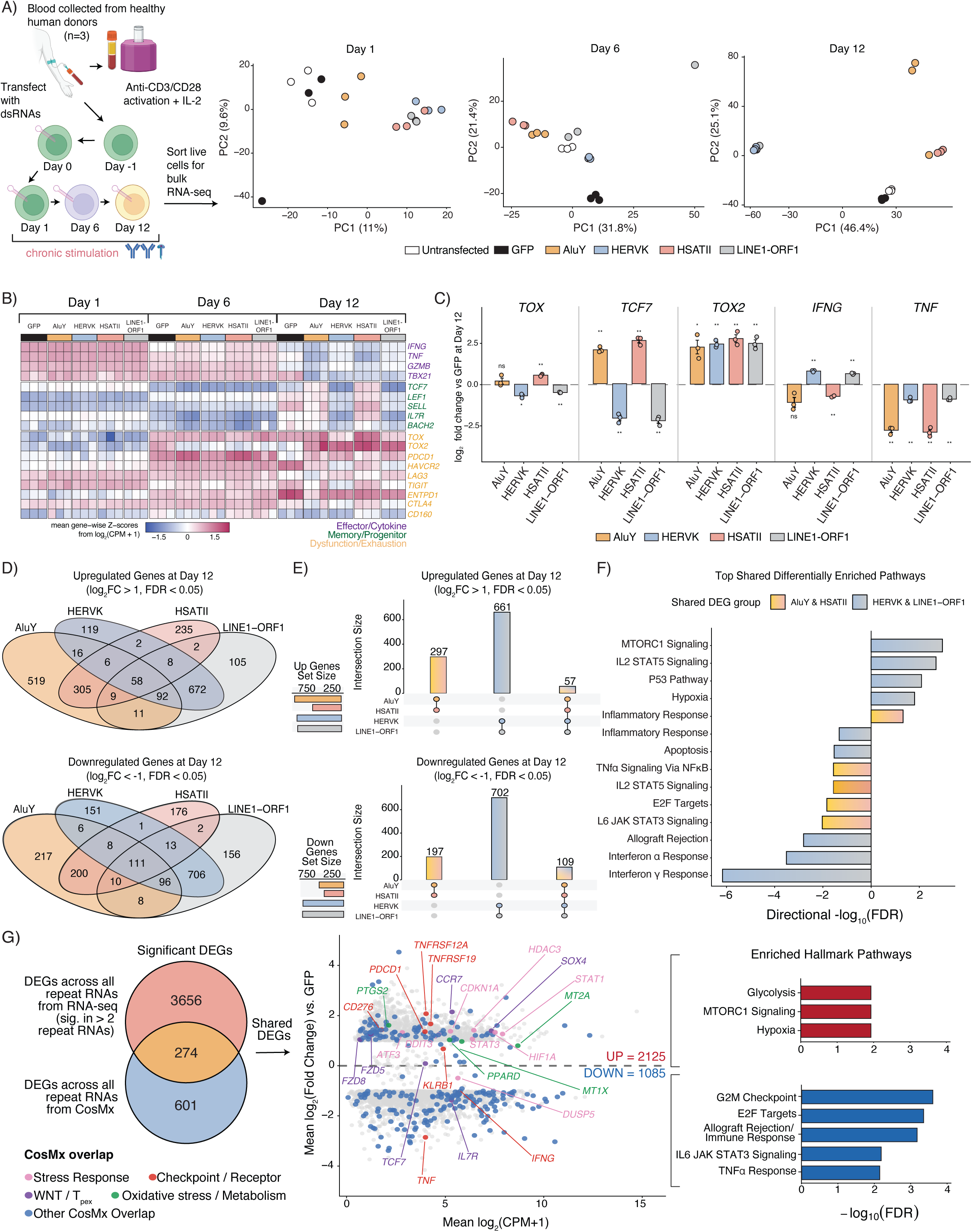
Double-stranded repeat RNAs induce distinct transcriptional programs associated with CD8⁺ T cell dysfunction. **A)** Schematic diagram of PBMC and CD8^+^ T cell isolation from healthy human donors. Activation via anti-CD3/CD28 T cell activator and human IL-2 stimulation followed by either transfection with dsRNAs of repetitive element or GFP or no transfection. Chronic stimulation was performed with persistent addition of anti-CD3/CD28 T cell activator and human IL-2 and passaging in T cell expansion medium every two days. Live cells were sorted and collected for bulk RNA-seq on Day 1, 6, and 12. PCA of RNA-seq on primary CD8^+^ T cells at Day 1, Day 6, and Day 12 after repeat RNA transfection under chronic stimulation. **B)** Temporal transcriptional programs associated with CD8⁺ T cell state following repeat RNA exposure. Heatmap showing expression of genes associated with effector/cytokine, memory/progenitor, and dysfunction programs in CD8⁺ T cells at Days 1, 6, and 12 following transfection with GFP control or the repeat RNAs *AluY, HERVK, HSATII,* and *LINE1-ORF1*. Cells were cultured under the indicated stimulation condition, with biological replicates shown within each treatment. Expression values were calculated as log₂(CPM + 1) and standardized independently for each gene across samples to generate gene-wise Z-scores; replicate values are displayed individually within each treatment. Genes were grouped into effector/cytokine (*IFNG, TNF, GZMB, TBX21*), memory/progenitor (*TCF7, LEF1, SELL, IL7R, BACH2*), and dysfunction (*TOX, TOX2, PDCD1, HAVCR2, LAG3, TIGIT, ENTPD1, CTLA4, CD160*) programs. Red indicates expression above the gene-specific mean and blue indicates expression below the gene-specific mean (scale capped at Z = ±1.5). Highlighted genes denote representative markers emphasized for each transcriptional program. **C)** Repeat RNA-dependent transcriptional changes in CD8⁺ T cell state-associated genes at Day 12. Expression of *TCF7, TOX2, IFNG, TNF,* and *TOX* in CD8⁺ T cells at Day 12 following transfection with *AluY, HERVK, HSATII,* or *LINE1-ORF1*. Values are shown as log₂ fold change relative to the matched *GFP*-transfected control, with the dashed horizontal line indicating no change relative to *GFP*. Bars represent the mean and individual points represent biological replicates (n = 3); error bars indicate SEM. Positive values indicate increased expression and negative values indicate decreased expression relative to *GFP*. Statistical significance was determined for each repeat RNA relative to matched *GFP* controls, with multiple-testing correction applied. ns, not significant; *P.adj < 0.05; **P.adj < 0.01. **D)** Venn diagrams of shared and unique upregulated (top; log_2_FC > 1, FDR < 0.05) and downregulated (bottom; log_2_FC < -1, FDR < 0.05) between CD8⁺ T cells transfected with *AluY, HERVK, HSATII*, and *LINE1-ORF1* normalized to *GFP* at Day 12 after transfection. **E)** Comparison of significant genes upregulated (top) or downregulated (bottom) by corresponding repeat RNA transfection. **F)** Hallmark pathway enrichment analysis of shared DEG groups (AluY & HSATII; HERVK & LINE1-ORF1) transcriptional changes. Represented pathways enriched among top shared upregulated and downregulated genes are shown, with bar length representing directional −log₁₀(FDR). **G)** Left: Venn diagram comparing significant DEGs identified across repeat RNA conditions by bulk RNA-seq with DEGs associated with repeat RNAs in CosMx spatial transcriptomic analysis. Of the identified DEGs, 274 were shared between the two datasets, while 3,656 and 601 were unique to the RNA-seq and CosMx analyses, respectively. Middle: MA-style plot showing mean log₂(CPM+1) expression versus mean log₂ fold change relative to GFP control for RNA-seq DEGs. Genes overlapping with the CosMx analysis are highlighted and selected genes are labeled according to functional category, including stress response, checkpoint/receptor, Wnt/Tpex, oxidative stress/metabolism, and other CosMx-overlapping genes. The dashed horizontal line indicates no change relative to GFP; 2,125 genes were increased and 1,085 genes were decreased. Right: Hallmark pathway enrichment analysis of the RNA-seq transcriptional changes. Representative pathways enriched among upregulated genes (top) and downregulated genes (bottom) are shown, with bar length representing −log₁₀(FDR).

To characterize the temporal evolution of repeat RNA-induced transcriptional states, we examined gene set enrichment across T cell functional programs relative to matched GFP-transfected controls (Fig. 4B, and fig. S7C; tables S16-18). Under chronic stimulation, repeat RNA exposure produced increasingly divergent transcriptional responses over time (Fig. 4B). However, under acute stimulation, transfection by all four repeat RNAs appears to promote an overall progenitor and hyperactivated state (fig. S7, C and D). These findings are consistent with the progressive development of T cell dysfunction following sustained activation, whereby persistent stimulation promotes increased inhibitory receptor expression and ultimately contributes to functional exhaustion (Fig. 3E, and fig. S5, A and B) (^34,44,45^). At Days 1 and 6, all repeat RNA conditions were dominated by shared IFN-response and activation programs (Fig. 4B, and fig. S7C). By Day 12 under chronic stimulation, these responses became subclass-dependent and resolved into two patterns. *HERVK* and *LINE1-ORF1* downregulated *TCF7* while upregulating *TOX* and *TOX2* relative to GFP, consistent with a terminal exhaustion state (Fig. 4, B and C) (^46,47^). AluY and HSATII instead raised *TCF7* alongside *TOX* and *TOX2* and lowered *IFNG* and *TNF,* indicating an exhaustion-like state that nonetheless retained memory and progenitor features (Fig. 4, B and C). Under acute stimulation, by contrast, all four repeat RNAs promoted a progenitor/memory and hyperactivated signature (fig. S7, C and D), in line with the enhanced effector output seen functionally.

To investigate the transcriptional consequences of repeat RNA expression in chronically stimulated CD8⁺ T cells, we performed differential gene expression analysis comparing cells transfected with individual repeat RNAs (*AluY, HERVK, HSATII,* and *LINE1-ORF1*) against GFP-transfected controls at Day 12. Analysis of significantly upregulated (log₂FC > 1, FDR < 0.05) and downregulated (log₂FC < −1, FDR < 0.05) genes revealed substantial overlap among repeat RNA conditions, suggesting that distinct repeat RNA subclasses induce both shared and repeat-specific transcriptional responses (Fig. 4D). Notably, *AluY* and *HSATII* exhibited a substantial overlap in upregulated genes (n = 297), whereas *HERVK* and *LINE1-ORF1* shared an even larger set of upregulated genes (n = 661). A similar pattern was observed among downregulated genes, with 197 genes shared between *AluY* and *HSATII* and 702 genes shared between *HERVK* and *LINE1-ORF1* (Fig. 4E; tables S19-22). These findings suggest that *AluY* and *HSATII* induce more similar transcriptional responses, while *HERVK* and *LINE1-ORF1* form a second transcriptionally related group.

To characterize the biological pathways associated with these shared transcriptional changes, we performed pathway enrichment analysis on the overlapping differentially expressed genes (DEGs). Genes shared between *HERVK* and *LINE1-ORF1* were enriched for pathways associated with mTORC1 signaling, IL2–STAT5 signaling, p53 signaling, and hypoxia, whereas negatively enriched pathways included interferon-α and interferon-γ responses, inflammatory responses, and apoptosis (Fig. 4F). In contrast, genes shared between *AluY* and *HSATII* were associated with reduced enrichment of pathways involved in cell-cycle progression and immune activation, including E2F targets, IL6–JAK–STAT3 signaling, IL2–STAT5 signaling, and TNFα signaling via NF-κB. Yet despite these divergent pathway signatures, both groups upregulated the exhaustion-defining transcription factors TOX and TOX2 by Day 12, indicating that structurally distinct repeat RNAs converge on a shared program of CD8⁺ T cell dysfunction through non-identical transcriptional routes.

### In vitro repeat RNA exposure recapitulates tumor-associated CD8⁺ T cell programs

Finally, we asked whether this in vitro program is relevant to repeat RNA biology in patients. We intersected the genes differentially expressed following repeat RNA transfection (chronic stimulation, Day 12) with those whose expression correlated with repeat RNA abundance in CD8⁺ T cells across our CosMx tumor datasets. We identified shared pathway genes overlapping between the two analyses (Fig. 4G), including core regulators of T cell activation and dysfunction (*PDCD1, TNFRSF9, TNFRSF12A, CCR7, TCF7, IL7R, IFNG)*, alongside genes involved in stress responses, transcriptional regulation, and cellular metabolism. Analysis of the shared gene set revealed enrichment of glycolysis, mTORC1 signaling, and hypoxia among positively regulated pathways, whereas negatively regulated pathways included G2M checkpoint, E2F targets, allograft rejection/immune response, IL6–JAK–STAT3 signaling, and TNFα signaling. The signature mirrors the metabolic-up/immune-down program of the terminal HERVK/LINE1 group, indicating that the dysfunction elicited by synthetic repeat RNA in vitro reproduces the transcriptional landscape of repeat-high CD8⁺ T cells in human tumors (^31,48,49^).

### Reverse transcriptase inhibition restores CAR T cell cytotoxicity and attenuates repeat RNA-induced dysfunction

Chimeric antigen receptor (CAR) T cell therapy efficacy in solid tumors, such as PDAC and CRC, remains limited primarily due to physical barriers and immunosuppressive cues in the TME which drive adoptively transferred T cells into an exhausted, dysfunctional state (^50^). We reasoned that repeat RNA might be one such cue. B7-H3 (CD276), broadly overexpressed in PDAC and CRC and linked to immune evasion, provides a clinically relevant CAR target (^51,52^). We transfected anti-B7-H3 CAR CD8^+^ T cells with dsRNAs for *AluY, HERVK, HSATII*, or *LINE1-ORF1* (ds*β-actin* as stringent endogenous-transcript control), treated them on Day 4 with increasing concentrations (0, 10, or 100 µM) of the RT inhibitor tenofovir disoproxil fumarate (TDF), and after chronic stimulation, during which TDF was washed out with media, co-cultured them with patient-derived PDAC cells, monitoring tumor growth by live-cell imaging (Fig. 5A; table S23).

**Figure 5.**
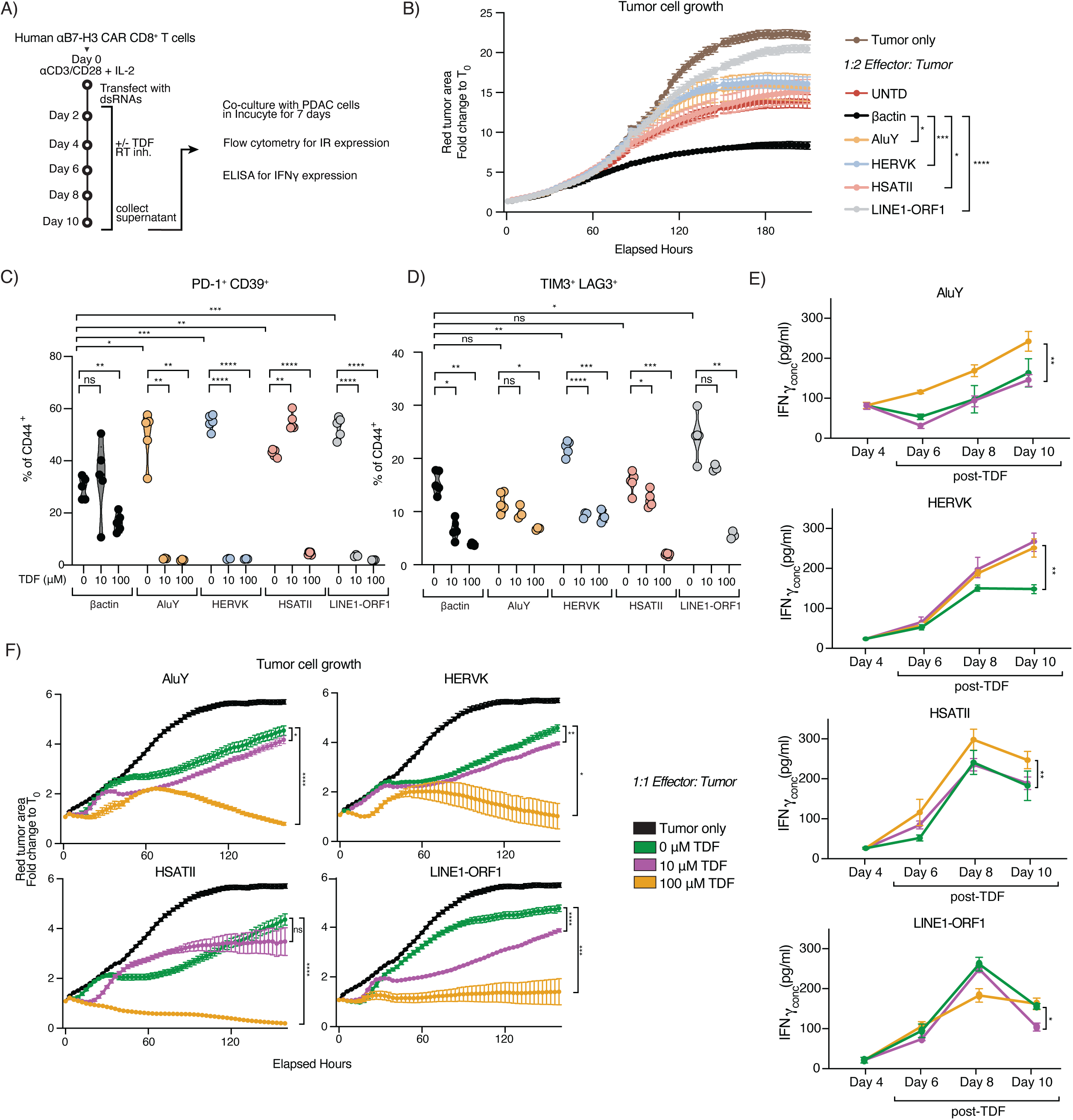
Transfection of repetitive elements increase exhaustion-like phenotype in anti-B7-H3 CAR CD8^+^ T cells and reduce killing efficacy of PDAC cell lines. A) Schematic of the experimental workflow. Anti-B7-H3 CAR CD8⁺ T cells were transfected with in vitro-transcribed double-stranded RNAs (IVT-dsRNAs) corresponding to β-actin, AluY, HERVK, HSATII, or LINE1-ORF1 and subjected to chronic stimulation. B) Tumor cell growth following co-culture with repeat RNA-transfected anti-B7-H3 CAR CD8⁺ T cells at a 1:2 effector-to-tumor ratio. Tumor growth was monitored by Incucyte live-cell imaging and quantified as the fold change in red fluorescent tumor area relative to the initial time point (T0). Tumor-only controls are shown alongside repeat RNA conditions. C-D) Flow cytometric quantification of exhaustion-associated inhibitory receptor coexpression in repeat RNA-transfected CAR CD8⁺ T cells following treatment with 0, 10, or 100 µM TDF. Frequencies of PD-1⁺CD39⁺ (C) and TIM-3⁺LAG-3⁺ (D) cells are expressed as percentages of CD44⁺ T cells. Individual points represent replicate measurements. E) Longitudinal IFN-γ secretion following TDF treatment in CAR CD8⁺ T cells transfected with AluY, HERVK, HSATII, or LINE1-ORF1 IVT-dsRNAs. IFN-γ concentrations were measured on Day 4 before TDF administration and on Days 6, 8, and 10 following treatment with 0, 10, or 100 µM TDF. Lines represent mean IFN-γ concentrations, with error bars indicating variability among replicate wells. Statistical comparisons were performed between 0 µM and the corresponding 10 or 100 µM TDF conditions at each post-treatment time point. F) Effect of TDF treatment on CAR T-cell-mediated tumor killing. Repeat RNA-transfected CAR CD8⁺ T cells were treated with 0, 10, or 100 µM TDF before co-culture with PDAC cells at a 1:1 effector-to-tumor ratio. Tumor growth was quantified by Incucyte imaging as fold change in red fluorescent tumor area relative to T0. Each panel represents the indicated repeat RNA. For panels C-D and E, measurements represent technical replicate wells from a single biological experiment. Exploratory comparisons were performed using two-way ANOVA with mixed-effects correction. Statistical significance is indicated as ns, not significant; *P < 0.05; **P < 0.01; ***P < 0.001; ****P < 0.0001.

Repeat RNA-transfected CAR T cells exhibited impaired cytotoxicity compared with β-actin controls, confirming that repeat RNA impairs CAR T cytotoxicity (Fig. 5B; table S24). Additionally, we assessed IFNγ cytokine production by anti-B7-H3 CAR CD8^+^ T cells across multiple timepoints following repeat RNA and *β-actin* transfections. We see that there is short-term decline and a long-term increase in IFNγ cytokine production following repeat RNA transfection compared to *β-actin* transfections (fig. S8A). We also see increased frequency of PD-1⁺CD39⁺ and TIM3⁺LAG3⁺ T cells following repeat RNA transfection compared to β-actin transfections (Fig. 5, C and D; table S25). Interestingly, though, increasing TDF treatment remarkedly reduced this population across repeat RNA conditions, particularly at 100 µM (Fig. 5, C and D). TDF treatment also reduced the frequency of TIM3⁺LAG3⁺ T cells, although the magnitude of reduction varied among repeat RNA subclasses (Fig. 5D).

In addition to reversal of IR expression, we observe increased IFNγ cytokine production with increased TDF doses by day 8 for anti-B7-H3 CAR CD8^+^ T cells transfected with *AluY, HERVK*, and *HSATII* (Fig. 5E). In parallel, there is no significant effects of TDF treatment on anti-B7-H3 CAR CD8^+^ T cells transfected with β-actin (fig. S7B). Interestingly, there is a decline in IFNγ cytokine production in anti-B7-H3 CAR CD8^+^ T cells transfected with *LINE1-ORF1*. Lastly, we observe that impaired cytotoxicity is reversed by RT inhibition, as treating CAR T cells with TDF improved tumor suppression across all four repeat RNA conditions, with the greatest effect at 100 µM (Fig. 5F). TDF also improved killing by β-actin-transfected CAR T cells (fig. S8C), implying that it acts not only on the transfected repeats but on the endogenous repeat RNAs induced by chronic stimulation. Because TDF applied to tumor cells alone modestly increased their growth in a dose-dependent manner (fig. S8D), this T cell-intrinsic rescue was measured against an opposing tumor-intrinsic effect, and RT inhibition nonetheless counteracted repeat RNA-associated loss of CAR T function across subclasses, although with varying magnitude. Because TDF blocks reverse transcription rather than RNA sensing, and rescues even control cells carrying only endogenous repeats, these data implicate RT-dependent intermediates, rather than the repeat RNA itself, as a proximate driver of CD8⁺ T cell dysfunction, consistent with the RT-encoding subclasses (*HERVK, LINE1*) eliciting the most terminal program (Fig. 4)(*17*).

## DISCUSSION

The functional impairment of tumor-infiltrating CD8^+^ T cells represents a major barrier to effective antitumor immunity and immunotherapeutic response (^53,54^). Although persistent antigen stimulation, immunosuppressive signaling, and metabolic stress are well-established contributors to T cell dysfunction (^55–57^), the role of endogenous and exogenous repeat RNAs in regulating CD8^+^ T cell states remains poorly understood (^58^). Here, we identify repeat RNAs as previously underappreciated modulators of CD8^+^ T cell dysfunction and demonstrate their potential impact on CAR T cell therapies. The combination of customized repeat element spatial transcriptomics analyses of human PDAC and CRC specimens with *in vitro* functional analyses in primary human CD8^+^ T cells and B7-H3-directed CAR T cell models, we have established a relationship between repeat RNA abundance and altered CD8^+^ T cell state. Our findings suggest that distinct classes of repeat RNAs can induce divergent transcriptional responses while converging on dysfunctional phenotypes. Overall, this study suggests that repeat RNA expression is a potential regulatory component of T cell dysfunction within the TME.

Aberrant expression of repetitive elements has been extensively documented across human diseases, including cancer, where their transcriptional reactivation has been associated with genomic instability and activation of innate immune signaling pathways (^2,59–61^). Repeat element species are diverse and have been shown to stimulate antiviral sensing pathways that have been commonly described as “viral mimicry”. These viral-like species include dsRNAs that can stimulate RIG-I-like receptors, (RIG-I and MDA5), and protein kinase R (PKR) that triggers inflammatory signaling and interferon responses (^62,63^). We have shown that single-stranded RNAs (ssRNAs) are also capable of stimulating these responses (*12*) and that these species are reverse transcribed into complementary DNA (*14,17*). The latter has been shown to occur in cells undergoing senescence with activation of cGAS-STING detection of cytoplasmic DNA and subsequent IFN signaling (*10*). This demonstrated that repeat element dysregulation is cell context dependent, and the driver of senescence was through cDNA products of retrotransposon activity. Whereas viral mimicry in malignant cells may promote innate immune signaling and cellular plasticity, we show that repeat RNAs instead drive progressive functional impairment within CD8^+^ T cells. These observations underscore the importance of distinguishing tumor-intrinsic from immune cell-intrinsic consequences of repetitive element sensing, and the potential implications of tumor cell mediated repeat element delivery to immune cells as a mechanism of driving exhaustion and of accelerated aging.

Interestingly, different repeat RNA exposure to CD8^+^ T cells produced distinct transcriptional responses under acute and chronic stimulation. Acutely stimulated cells enriched interferon-associated pathways alongside increased IFNγ production, whereas chronically stimulated cells suppressed interferon-related programs and lost effector cytokine production, indicating that the same repeat RNA can be inflammatory or immunosuppressive depending on the activation context. The subclasses also diverged from one another, as *AluY* and *HSATII* increased expression of *TCF7* together with *TOX* and *TOX2*, consistent with an exhaustion-like but progenitor-retaining state, whereas *LINE1-ORF1* and *HERVK* reduced *TCF7* and drove a more terminal program. Notably, this split mirrors the retrotransposition biology of the elements, since *LINE1* and *HERVK* encode their own reverse transcriptase and are autonomously mobile, whereas *AluY* and *HSATII* are non-autonomous and depend on *LINE1* machinery. The most terminal dysfunction therefore tracked with the capacity for autonomous reverse transcription, while the residual subclass differences likely reflect sequence motif usage (*7*) and tertiary repeat RNA structures that remain to be defined.

In B7-H3-directed CAR T cells, repeat RNA exposure reduced expansion and impaired sustained tumor cell killing, suggesting that repeat-associated dysfunction can compromise therapeutically relevant T cell functions. Interestingly, some repeat RNA conditions initially enhanced cytotoxicity following transfection, whereas prolonged culture resulted in diminished antitumor activity. Consistent with the acute versus chronic divergence above, some conditions transiently enhanced cytotoxicity soon after transfection before antitumor activity declined with prolonged culture, suggesting that early activation gives way to progressive loss of functional competence through reduced cytotoxicity, impaired expansion or survival, or altered differentiation. Inhibiting reverse transcription with TDF partially reversed this dysfunction and improved CAR T cell tumor control, implicating a reverse-transcribed DNA intermediate as a significant contributor to alter T cell states. This could act through cytoplasmic cDNA sensing, for example via cGAS-STING as in repeat-induced senescence (*10*), or through genomic reintegration of repeat sequences; distinguishing these possibilities will require additional studies. Importantly, the use of nucleotide reverse transcriptase inhibitors offers a path for rapid clinical applicability of reversing or halting T cell dysfunction induced by cancer cell derived repeat RNA infection.

Collectively, our findings identify repeat RNAs as previously underappreciated contributors to CD8⁺ T cell dysfunction. By linking repeat RNA abundance to altered differentiation-associated transcriptional programs, increased inhibitory receptor expression, diminished effector cytokine production, and impaired CAR T cell activity, this study extends the biological significance of repetitive elements beyond tumor-intrinsic viral mimicry. These findings suggest that targeting repeat RNA-associated pathways may offer new opportunities to preserve T cell function and improve immunotherapeutic responses in solid tumors.

## METHODS AND MATERIALS

### EXPERIMENTAL MODEL AND SUBJECT DETAILS

Our research complies with all relevant ethical regulations. Fresh whole blood and/or peripheral blood mononuclear cells (PBMCs) are sourced from commercial vendors Research Blood Components and STEMCELL.

### CosMx SMI patient dataset collection

Two independent datasets were analyzed, both of which were produced using the CosMx SMI platform during separate experiments. One dataset is comprised of PDAC patient samples, is a reprocessed version of data previously published by our group (*12*), and employs a legacy 965-gene RNA panel that is not commercially available. We also analyzed a novel dataset comprised of colorectal cancer (CRC) patient samples generated using the 6K Discovery panel. Importantly, in both datasets, custom spike-in probes were used, enabling quantification of select retrotransposons. A summary of the datasets we analyze in our study is shown in Supplemental Table 1.

## METHOD DETAILS

### CosMx SMI sample preparation and data collection

Spatial RNA distributions in all tumor FFPE and TMA were detected following published SMI standard protocol (^64^). In brief, 5-μm tumor sections were baked overnight at 60°C to ensure section adherence to the glass slides. Then the baked samples went through deparaffinization, proteinase K digestion, and heat-induced epitope retrieval (HIER) procedures to expose target RNAs and epitopes using Leica Bond Rx system. After rinsing samples with DEPC H_2_O twice, samples were incubated in 1:1000 diluted fiducials (Bangs Laboratory) in 2X SSCT (2X SSC, 0.1% Tween 20) solution for 5 min at room temperature. Excessive fiducials were removed by rinsing the samples with 1X PBS, followed by fixation with 10% neutral buffered formalin (NBF) for 5 min at room temperature. Fixed samples were rinsed with Tris-glycine buffer (0.1 M glycine, 0.1M Tris-base in DEPC H_2_O) and 1X PBS for 5 min each before blocked using 100 mM N-succinimidyl acetate (NHS-acetate, ThermoFisher) in NHS-acetate buffer (0.1 M NaP, 0.1% Tween 20, pH 8 in DEPC H_2_O) for 15 min at room temperature. Prepared samples were rinsed with 2X saline sodium citrate (SSC) for 5 min and then Adhesive SecureSeal™ Hybridization Chamber (Grace Bio-Labs) was placed to cover the sample. ISH probe mix (1 nM ISH probes, 1X Buffer R, 0.1 U/μL SUPERase⋅In™ in DEPC H_2_O) was prepared by denaturing 980-plex RNA ISH probes at 95°C for 2 min and then placed on ice before making ISH probe mix. Hybridization occurred at 37°C overnight after sealing the chamber to prevent evaporation. After the overnight hybridization, samples were washed with 50% formamide (VWR) in 2X SSC at 37°C for 25 min for 2 times, rinsed with 2XSSC for 2 min for 2 times at room temperature, and then blocked with 100 mM NHS-acetate for 15 min. After blocking, washed the samples twice using 2X SSC for 2 min at room temperature. Custom-made slide cover was attached to the sample slide to form a flow cell.

Prepared samples were loaded to CosMx SMI instrument and went through data collection, image processing, feature extraction, and cell segmentation procedures following published protocols (*12*). Transcript profiles of individual cells were generated by combining target transcript location and cell segmentation information and then fed into downstream data analysis.

### Primary human CD8^+^ T cell isolation and culture

PBMCs were isolated from fresh whole blood sourced from commercial vendors Research Blood Components and STEMCELL via Ficoll-Paque isolation protocol (^65^). CD8^+^ T cells were isolated and enriched from PBMCs using the EasySep^TM^ Human Naïve CD8^+^ T cell Isolation Kit from STEMCELL Technologies (STEMCELL Cat# 19258) and then resuspended in ImmunoCult^TM^-XF T Cell Expansion Medium (STEMCELL Cat# 10981) and supplemented with 1:40 dilution of ImmunoCult^TM^ Human CD3/CD28 T Cell Activator and 50 ng/mL of human IL-2 (Peprotech Cat#200-02). Cells were seeded at a concentration of 3.75 × 10⁵ cells/mL in 96 well U-bottom plates. Cells were kept in these activation conditions for 24 h at the beginning of all experiments and stimulation conditions. CD8^+^ T cell purity was verified via flow cytometry. Cells were passaged every two days and maintained at 3.75 × 10⁵-1.0 × 10^6^ cells/mL.

### B7-H3 targeting CAR T cell culture

CD8⁺ T cells derived from patient PMGH752 and engineered to express an anti-B7-H3 chimeric antigen receptor (CAR) (termed “anti-B7-H3 CAR CD8^+^ T cells”) were generously provided by the laboratory of Dr. Marcela Maus (Massachusetts General Hospital, Boston, MA) (^51,52^). The anti-B7H3-CAR CD8^+^ T cells were resuspended in ImmunoCult^TM^-XF T Cell Expansion Medium (STEMCELL Cat# 10981) and supplemented with 1:40 dilution of ImmunoCult^TM^ Human CD3/CD28 T Cell Activator and 50 ng/mL of human IL-2 (Peprotech Cat#200-02). Cells were seeded at a concentration of 3.75 × 10⁵ cells/mL in 96 well U-bottom plates. Cells were kept in these activation conditions for 24 h at the beginning of all experiments and stimulation conditions. Cells were passaged every two days and maintained at 3.75 × 10⁵-1.0 × 10^6^ cells/mL.

### PDAC cell line culture

Patient-derived PDAC cell line (PDAC9) was isolated from metastatic ascites from patients under a discarded tissue protocol in accordance with the Massachusetts General Hospital (MGH) IRB protocol 2011P001236 as previously described (^66^). For live-cell imaging and cytotoxicity assays, PDAC cell lines were genetically engineered to express the fluorescent reporter mCherry, enabling longitudinal monitoring of tumor cell growth and CAR T-cell-mediated cytotoxicity. PDAC cells were maintained in Dulbecco’s Modified Eagle Medium (DMEM; Gibco, cat. no. 11965092) supplemented with 10% (v/v) fetal bovine serum (FBS), 100 U/mL penicillin, and 100 μg/mL streptomycin (Gibco, cat. no. 15140122). Cells were incubated at 37°C in the incubator supplied with 5% of CO_2_. Supernatants of cell lines were collected and regularly tested for mycoplasma contamination with the MycoAlert™ PLUS mycoplasma detection kit (Lonza, cat# LT07-705).

### *In vitro* T cell exhaustion assay

To induce exhaustion, chronic stimulation was performed with repeated addition of fresh ImmunoCult^TM^ Human CD3/CD28 T Cell Activator and 50 ng/mL of human IL-2 in ImmunoCult^TM^-XF T Cell Expansion Medium every two days. In contrast, acutely stimulated cells were maintained in ImmunoCult^TM^-XF T Cell Expansion Medium and passaged every two days. Cells were analyzed on Day 1, 6, and 12, as described in results.

### *In vitro* transcribed RNA synthesis

pCRII-TOPO-HSATII (chromosome 10), pCRII-TOPO-LINE1-ORF1, pCRII-TOPO-HERVK (env) were previously used for IVT RNA synthesis (^12^). AluY was amplified from GeneArt Clone pMX vector (purchased from ThermoFisher Scientific) by PCR and inserted into pCRII-TOPO dual promoter TA cloning vector (TOPO TA Cloning Kit; Thermo Fisher Scientific, cat# K461020). Fragments were amplified by PCR with M13 forward/reverse primers and subjected to in-vitro transcription with SP6 (MEGAscript SP6 transcription kit, Thermo Fisher Scientific, cat# AM1330) and T7 (MEGAscript T7 transcription kit, Thermo Fisher Scientific, cat# AM1334) following manufacturer’s instruction. This included a Turbo DNase digestion after RNA transcription to remove DNA. Then, in-vitro transcribed repeat RNAs were purified with Megaclear Transcription Clean-Up Kit (Thermo Fisher Scientific, cat# AM1908) and quantified. For IVT RNA fluorescence labeling, amplified HSATII, LINE1-ORF1, HERVK, and AluY fragments were transcribed with ChromaTide Alexa Fluor 488-5-UTP (Invitrogen, cat# C11403) following manufacturer’s protocol. Each of RNA was annealed and validated as dsRNAs. Each of RNA was then transfected using Jetmessenger, mRNA Transfection Reagent (Polyplustransfection, cat# 101000005) following manufacturer’s instruction. As a negative control, CleanCap GFP mRNA (TriLink Biotechnologies, cat# L-7601-100) sense and anti-sense ssRNAs (IDT Custom Gene Synthesis) were annealed and validated as dsRNAs. IVT *ACTB (ßactin)* RNA from SP6/T7 transcription kit was also used as negative control (Fig. 5). For IVT RNA qualification, Antarctic phosphatase (New England Biolabs, cat# M0289S) was treated to each IVT RNA after annealing then purified.

### RT-qPCR

Total RNA extraction was performed using the miRNeasy Micro Kit (QIAGEN, cat#1071023) according to the manufacturer’s instruction. DNase digestion was performed for all RNA purifications using RNase-Free DNase Set (QIAGEN, cat#79254). Total of 500 ng of RNA was reverse transcribed using TaqMan Reverse Transcription Reagents (Invitrogen, cat# N8080234). RT-qPCR was conducted using the PowerUp SYBR Green Master Mix (Applied Biosystems, cat# A25742) on QuantStudio3 (Thermo Fisher Scientific). The following primers were used: *GAPDH* Forward 50-CTTTGCAGCAATGCCTCCTG-30 , Reverse 50-GAAAGGTGGGAGCCTCAGTC-30; *ALUY* Forward 50-CGGTGGCTCACGCCTGTAAT-30, Reverse 50-CGAGACTCCGTCTCAGAGCG-30; *TOX* Forward 50-CCATTCTCTGTGTCACCCCA-30, Reverse 50-CCCACCACAAACAGGTAAGC-30; *TCF7* Forward 50-CCTCTTCCCTGTTGCAGTGG-30, Reverse 50-TGTGTCACTAGGCACTCACG-30; *HSATII* Forward 50-CATTCATTCCATTAGATGATTCCA-30, Reverse 50-CACCAAACGGAAAAAAACGGA-30; *LINE1-ORF1* Forward 50-GAAAACCAAGGCTCGAGAAC-30, Reverse 50-AAACTTCCCTTCTCGCTTCA-30; *HERVK* Forward 50-TGGCTGACAGTCTGGAAGAA-30, Reverse 50-CAGGTTCTCCTGAGGCTTCA-30. Relative gene expression was quantified using the comparative cycle threshold (2^−ΔΔCt^) method. Ct values for each target gene were normalized to the housekeeping gene *GAPDH* (ΔCt = Ct_target − Ct_GAPDH). Relative expression was subsequently calculated by normalizing ΔCt values to the corresponding control condition (ΔΔCt = ΔCt_sample − ΔCt_control), and fold changes were determined as 2^−ΔΔCt^.

### Flow Cytometry and FACS

Live/dead cell discrimination was performed using Ghost Dye^TM^ Violet 510 (Tonbo Biosciences, cat# 13-0870-T500). Biolegend Surface antibodies used in this study were as follows: Brilliant Violet 650™ anti-human CD366 (TIM-3) (F38-2E2), Spark Blue™ 550 anti-human CD8 (SK1), PE anti-human CD279 (PD-1) (A17188A), PE/Fire™ 640 anti-human TIGIT (VSTM3) (A15153G), PE/Cyanine7 anti-human CD39 (A1), APC anti-human CD223 (LAG-3) (7H2C65), APC/Fire™ 750 anti-human CD27 (O323), Brilliant Violet 605™ anti-human CD69 (FN50), and Pacific Blue™ anti-human CD44 (BJ18). All data were collected using the BD FACSymphony A5 (BD Biosciences) system or the SH800S Cell Sorter (Sony Biotechnology) and analyzed using FlowJo (Tree Star) and SPICE 6 (NIAID Vaccine Research Center).

### Bulk RNA-seq sample processing

Total RNA extraction was performed using the miRNeasy Micro Kit (QIAGEN, cat#1071023) according to the manufacturer’s instruction. DNase digestion was performed for all RNA purifications using RNase-Free DNase Set (QIAGEN, cat#79254). RNA for RNA-seq had a mean RIN of 9.2. RNA-seq libraries were generated by Plasmidsaurus using NovaSeq X Plus with custom analysis and annotation.

### Measurement of cytokine production

Supernatant was collected from cell cultures on Day 1, 6, and 12 after cell pellets were spun down. Luminex® xMAP® technology was used to quantitatively and simultaneously detect fifteen human cytokines, chemokines, and growth factors simultaneously. Fifteen markers were measured in the samples using the Eve Technologies’ Human Cytokine Proinflammatory Focused 15-Plex Discovery Assay® Array (HDF15) as per the manufacturer’s instructions for use (MILLIPLEX® Human Cytokine/Chemokine/Growth Factor Panel A Magnetic Bead Panel Cat. # HCYTA-60K, MilliporeSigma, Burlington, Massachusetts, USA). The 15-plex consisted of GM-CSF, IFN-γ, IL-1β, IL-1Ra, IL-2, IL-4, IL-5, IL-6, IL-8/CXCL8, IL-10, IL-12(p40), IL-12(p70), IL-13, MCP-1/CCL2 and TNF-α. The multiplexing analysis was performed by Eve Technologies Corporation (Calgary, Alberta, Canada) using the Luminex® 200™ system (Luminex Corporation/DiaSorin, Saluggia, Italy) with Bio-Plex Manager™ software (Bio-Rad Laboratories Inc., Hercules, California, USA). The observed concentration was the concentration corresponding to the measured fluorescence intensity (FI) value calculated with the standard curve. The FI was the median reporter fluorescence intensity value of the bead population for a specific analyte in arbitrary fluorescence intensity units. Additional assays for IFN-γ production were performed with Human IFN gamma ELISA Kit (ThermoFisher Scientific, Cat. # KHC4021).

### Reverse transcriptase inhibitor treatment

To investigate whether reverse transcription contributes to repeat RNA-associated CAR T-cell dysfunction, transfected CAR CD8⁺ T cells were treated with the reverse transcriptase inhibitor tenofovir disoproxil fumarate (TDF) at final concentrations of 0, 10, or 100 µM. TDF treatment was initiated following Day 4 supernatant collection. Cells were subsequently maintained under their respective treatment conditions, thus washing out TDF treatments by Day 6, and supernatants were collected at the indicated time points for IFN-γ quantification. CAR T cells were also evaluated for inhibitory receptor co-expression and tumor cell cytotoxicity following treatment (Figure 5A, C–F).

### CAR T-cell-mediated tumor cytotoxicity assay

The cytotoxic activity of repeat RNA-transfected CAR CD8⁺ T cells were evaluated by co-culture with pancreatic ductal adenocarcinoma (PDAC) tumor cells expressing a red fluorescent reporter. Tumor cells were co-cultured with CAR T cells at effector-to-tumor (E) ratios of 1:2 or 1:1, as indicated. Experimental conditions included tumor-only controls, untransduced T cells, β-actin-transfected CAR T cells, and CAR T cells transfected with AluY, HERVK, HSATII, or LINE1-ORF1 IVT-dsRNAs. For experiments assessing reverse transcriptase inhibition, CAR T cells were treated with 0, 10, or 100 µM TDF before co-culture.

Tumor cell growth was monitored using an Incucyte live-cell imaging system over approximately 7 days. Red fluorescent tumor area was quantified longitudinally and normalized to the initial measurement (T0) to calculate fold change in tumor growth. Tumor growth curves were generated for each experimental condition to assess differences in CAR T-cell-mediated tumor control (Figure 5B–C).

## QUANTIFICATION AND STATISTICAL ANALYSIS

### Analysis summary

Statistical analysis and all software used is detailed in the above sub-sections. For all experiments, p values were calculated using PRISM10 GraphPad unpaired two-tailed Student’s t test, one-way ANOVA or two-way ANOVA, Wilcoxon signed-rank test, or otherwise stated, and p-values of less than 0.05 were considered significant. Further statistical details for experiments can be found in the figure legends.

### CosMx data pre-processing and quality control

Each of our three datasets was processed independently, using an identical pipeline (Box 1). The first step of this pipeline was manual sample selection. Considering the plan to establish T cell subtypes, samples with high count depth (i.e. high RNA counts per cell) were chosen so that signal for canonical T cell marker genes, which are generally expressed at low levels, could be confidently quantified. Moreover, relatively high signal is needed for effective use of transcript density-based segmentation refinement tools, such as *ProSeg*, which was utilized (^67^). With these considerations in mind, all samples were manually screened based on count depth. For the 1K-gene-panel datasets, only samples with >100 counts/cell for analysis were selected. For the 6K-gene-panel dataset, samples with >200 counts/cell were selected. Furthermore, immunofluorescent images of each sample were manually reviewed and excluded when extensively damaged or broken. A summary of excluded samples and the reasons for exclusion can be found table S2.

#### Box 1. CosMx dataset processing pipeline.

STEP 1: Pre-QC Actions

*Manual sample selection* → *Segmentation refinement with ProSeg*

STEP 2: QC and Processing

*Cell QC* → *Dimensionality reduction with scVI* → *Leiden clustering*

STEP 3: Annotation

*Find cluster markers* → *Broad annotation* → *Subset to T and NK cells* → *Granular cell-typing with*

#### HieraType

After sample selection, the *ProSeg* algorithm was run for each remaining sample to refine cellular boundaries in a way that reduces contaminating signal between adjacent cells. Importantly, *ProSeg* was run for each sample independently and non-RNA probes (e.g. negative control probes) were not included as input. In addition, *Cellpose* segmentation was used as the necessary prior for running *ProSeg* by providing the cell ID column name to the function call (^68^). As output, *SpatialData* objects were acquired for each sample, which were then concatenated to re-form each of the three datasets for use in the remainder of the pipeline (^69^).

Next, cell-level quality control (QC) was performed. For each of the datasets that utilizes a 1K-gene panel, cells with <15 counts were flagged as low-depth. For the 6K-gene panel CRC dataset, cells with <30 counts were flagged. Furthermore, the *scuttle* package was used to identify sample-wise low-depth outliers (^70^). Within each sample, total counts of each cell were log-transformed. Any cell with a log-total counts value less than the median minus 3 MADs for this metric was considered an outlier. Finally, across all samples, any cell with a log-volume (*ProSeg* estimates 3D size) not within 3 MADs of the global median for this metric was considered a size outlier. All flagged cells were subsequently filtered.

Cell-level QC can disrupt the tissue architecture at play, obscuring downstream spatial analyses. To account for this fact, the proportion of cells filtered during QC for every sample was recorded (table S3). Any sample with greater than 15% of cells filtered was flagged and manually reviewed. Unless most of the filtered cells were clearly artifact or necrosis, these samples were labeled as “non-spatial” to convey that any rigorous spatial analysis should not involve them.

### CosMx data cell type annotation

Unlike most spatial transcriptomics datasets, each of our three datasets is comprised of many samples. These samples were archived for variable lengths of time, under different conditions. Furthermore, even within the same dataset, the samples were placed on different slides and run on the CosMx instrument at different times. Therefore, sample-level batch effects were anticipated and accounted for. To mitigate these effects, dimensionality reduction using *scvi-tools* was performed (^71^). Specifically, the Linear SCVI model was fit on raw counts with sample ID set as the batch key. With all genes present, the model was trained for 400 epochs, using a negative binomial likelihood to produce a 30-dimension latent space. This latent space was in turn used to produce integrated UMAP embeddings and to conduct Leiden clustering.

Of note, the Leiden clustering strategy was to create a 50-NN binary neighborhood graph, using cosine distance in the latent space. To construct this graph, the *hnsw* algorithm as implemented in the *BPCells* R package was used and run across many resolutions (^72^). For each dataset, the clustering choices alongside log total counts-normalized canonical marker gene expression were visualized. In ascending order, whichever resolution first reasonably captured the major cell type populations was selected as *de facto*.

Next, to ascertain cell type identities for the clusters, pseudo-bulk differential expression (DE) analysis was employed as previously described (^73^). Briefly, *presto* was used to collapse counts to the sample level within each Leiden cluster (^74^). Using a glmm, the expression of each gene was modeled, including cluster identity as a predictor. From our model, the marginal effect each cluster identity had on the expression of each gene could be estimated in terms of log_2_FC. Using log_2_FC and statistical significance, marker genes for each cluster were isolated and manually reviewed. Through this process, the clusters were annotated as broad cell types.

### Representative spatial density mapping

To visualize the spatial relationship between repeat RNA expression and CD8^+^ T cell dysfunction within individual fields of view (FOVs), smooth spatial density maps were generated for each quantity of interest. For each FOV, cells were binned onto a regular two-dimensional grid, and local mean expression was estimated using Gaussian kernel smoothing. Specifically, the Gaussian-weighted sum of expression values was divided by the Gaussian-weighted cell density, allowing robust estimation in regions of varying cellular density while avoiding bias from tissue gaps. Grid resolution was adapted to the number of cells within each FOV (approximately the square root of the total cell count, constrained between 30 and 140 bins per axis), and grid locations containing insufficient local cell density were excluded from downstream analysis. Because the density estimation depended only on relative cell positions, the approach was independent of the physical coordinate units used by individual datasets.

For each FOV, two spatial density maps were generated: (i) a repeat RNA-expression density map, representing the local mean expression of the selected repeat element, and (ii) a dysfunction density map, representing the local mean CD8^+^ T cell dysfunction score. When available, published per-cell dysfunction scores were used directly. Otherwise, dysfunction scores were calculated as the mean of per-gene z-scored expression values for dysfunction-associated marker genes (*ENTPD1, LAG3, PDCD1, TIGIT,* and *TOX*) measured within each dataset.

To quantify spatial co-localization between repeat RNA expression and CD8^+^ T cell dysfunction, Spearman correlation coefficients were calculated between the repeat-expression and exhaustion density maps across all grid locations containing valid values for both measures. Analyses were restricted to FOVs containing at least 300 cells and a minimum of 10 exhausted CD8^+^ T cells. In addition, a within-FOV cell-intrinsic metric was calculated as the difference in median repeat expression between CD8^+^ T cell clusters. FOVs were ranked according to the spatial correlation between repeat-expression and exhaustion density maps to identify representative examples for visualization.

For quality control, each FOV was also visualized using spatial scatter plots annotated with both broad (celltype_level1) and fine-grained (celltype_granular) cell-type annotations using the color palettes provided with each dataset. These maps were used to confirm the tissue architecture corresponding to regions of elevated repeat RNA expression and CD8^+^ T cell dysfunction.

For each dataset, outputs included individual four-panel FOV figures containing the repeat-expression density map, exhaustion density map, and the two cell-type annotation maps, together with montages of the highest-ranked FOVs and summary ranking tables. Because the density maps were generated using all cells within each FOV, repeat elements predominantly expressed by malignant cells (e.g., *HSATII*) primarily reflected the spatial distribution of tumor cells. Consequently, spatial co-localization between repeat expression and exhaustion should be interpreted as the proximity of exhausted CD8^+^ T cells to repeat RNA-high regions rather than direct evidence of cell-intrinsic repeat expression within CD8^+^ T cells.

Finally, to identify lymphoid cell sub-populations, we leveraged the *HieraType* R package (unpublished). We first subset to the “T.and.NK” population and devised a hierarchical list of canonical markers and nominal predictors of the cell states we expected to find in the tumor microenvironment. These marker-predictor lists will be made available as a supplemental material. Passing the raw counts, the neighborhood graph, and the cell IDs for “T.and.NK” cells as input, we obtained predicted cell types for all T cells and found reasonably distinct CD8^+^ T, CD4^+^ T, and NK populations (Fig. 1B and fig. S1C).

### Cell-type annotation and compartment classification

Cell-type identities were obtained from the existing annotations accompanying each CosMx spatial transcriptomics dataset. Broad cellular lineages were identified using the celltype_level1 annotation, while more specific cellular populations were identified using the celltype_granular annotation. Annotated cell types were organized into major tumor microenvironment compartments, including epithelial/tumor, stromal, innate immune, and adaptive immune populations. Epithelial and malignant cells were grouped within the epithelial/tumor compartment; fibroblasts and endothelial cells within the stromal compartment; myeloid cells and natural killer cells within the innate immune compartment; and CD4⁺ T cells, CD8⁺ T cells, and B cells within the adaptive immune compartment. These classifications were applied separately to each cancer dataset to account for differences in the cell populations represented across datasets. For downstream analyses of CD8⁺ T cell dysfunction, cells annotated as CD8⁺ T cells were identified using the granular cell-type annotations and retained for repeat RNA expression and transcriptional analyses.

### CD8⁺ T cell clustering in CosMx spatial transcriptomics datasets

CosMx spatial transcriptomics datasets from PDAC and CRC datasets were analyzed independently to characterize transcriptional heterogeneity within the lymphoid compartment. Cells annotated as CD8⁺ T cells, CD4⁺ T cells, or B cells were selected from each dataset for downstream analysis. Because T cell state represents a continuous transcriptional spectrum that is not readily separable in CosMx data, Leiden community detection was used to identify transcriptionally distinct cell populations based on gene expression profiles. Clusters corresponding to CD8⁺ T cells were subsequently identified and retained for analyses of repeat RNA expression and T cell dysfunction. Repeat RNA expression was evaluated for LINE1-ORF1, LINE1-ORF2, HSATII, HERVK, and HERVH, and cluster-level expression patterns were compared with dysfunction-associated genes, including *ENTPD1, LAG3, PDCD1, TIGIT,* and *TOX*. Analyses were performed separately for each cancer dataset to preserve dataset-specific transcriptional heterogeneity.

### CD8⁺ T cell pseudobulks and normalization

The ProSeg counts and cell-type annotation of the PDAC and CRC CosMx datasets. CD8^+^ T cells were kept if at least one other cell lay within 20 µm. Counts were summed over each patient’s CD8^+^ T cells to give one pseudobulk per patient; patients with at least 20 CD8^+^ T cells were analyzed (23 PDAC and 12 CRC). Genes present on both panels with a mean of more than 500 counts per million (CPM, relative to the summed counts of all shared genes) in the pseudobulks of each dataset (with at least 50 counts in total) were normalized together by the trimmed mean of M-values (TMM) method in edgeR (v4.8.2) (^75–77^). For each of *TOX, PDCD1, LAG3, ENTPD1* and *TIGIT*, log_2_ counts per million (prior count 2) were z-scored across patients within each dataset; the dysfunction score is the mean of the five z-scores. Repeat content is the summed count of the five repeat probes (*LINE1-ORF1, LINE1-ORF2, HSATII, HERVK, HERVH*), expressed as log_2_((count + 0.5) / TMM-normalized library size × 10^6^) and centered on the dataset mean.

The dysfunction score was regressed on repeat content by ordinary least squares with dataset as a covariate (score ∼ dataset + repeat content; 35 patients). The slope is reported per doubling of repeat content with its 95% confidence interval and two-sided t-test P value (Fig. 1D and fig. S2A). Because both variables are centered within dataset, the slope of the scatter in equals the model slope. For a permutation P value (fig. S2B), repeat content was permuted among patients within each dataset 10,000 times and the model refitted; P = (1 + number of permutations with |t| ≥ observed |t|) / 10,001. To ask whether the dysfunction genes rise with repeat content more than other expressed genes, the score was rebuilt 10,000 times from five genes drawn at random from the other normalized genes and the model refitted (fig. S2C); P = (1 + number of random sets with t ≥ observed t) / 10,001. Robustness was assessed by refitting after leaving out each patient in turn, and the difference between the datasets’ slopes by an F test of a dataset-by-repeat interaction. In Fig. 1E, rows show each gene’s z-score; the top rows show the dataset, repeat content and the dysfunction score, each standardized within dataset, with patients from both datasets ordered by repeat content relative to their dataset mean. Analyses used R 4.5.1 and Python 3.12 (matplotlib).

### Long-read scRNA-seq analysis

For comparison of CD8^+^ T cell signatures and repetitive element features from melanoma patient samples, we analyzed previously described long read sequencing from multiplexed arrays isoform sequencing (MAS-ISO-seq) (*25*). FASTQ files of 5’ sequenced reads were obtained. Cells were initially filtered to retain those with at least 100 detected genes and 150 total RNA counts. Following normalization, CD8^+^ T-enriched cells were identified using a module score calculated from *CD3D, CD3E, TRAC, CD8A, CD8B,* and *GNLY*, retaining cells with a positive module score. Highly variable features (n = 3,000) were identified, expression values were scaled, and principal component analysis (PCA) was performed using 50 components. A shared nearest-neighbor graph was constructed using the first 30 principal components, followed by graph-based clustering in Seurat at a resolution of 1.0. UMAP visualization was performed using the first 20 principal components, with 20 neighbors, a minimum distance of 0.15, and a spread of 1. CD8⁺ T cell states were subsequently characterized using transcriptional marker signatures, and six populations were retained for the final repeat RNA and dysfunction analyses. Repeat RNA expression, including *LINE1-ORF1, SINE/Alu, HSATII, HERVK,* and *HERVH* transcripts, was quantified for individual cells and compared across Seurat clusters. Repeat RNA expression z-scores were calculated by first determining the mean log-normalized expression of each repeat RNA subclass within each CD8⁺ T cell cluster, followed by standardization across clusters within each cancer dataset by subtracting the dataset-specific mean and dividing by the standard deviation. To assess T cell dysfunction, mean dysfunction score was calculated for each Seurat cluster from mean expression of canonical dysfunction-associated genes (*PDCD1, HAVCR2, LAG3, TIGIT, ENTPD1,* and *TOX*). Mean expression represents the average normalized expression of the dysfunction-associated gene set after subtraction of the average expression of expression-matched control genes to identify distinct clusters by Seurat. Mean dysfunction score for each Seurat cluster was compared against all other clusters using a two-sided Wilcoxon rank-sum test and p-values adjusted for multiple comparisons using the Benjamini-Hochberg false discover rate (FDR) method (^78^).

### Bulk RNA-seq analysis

Paired-end RNA-seq reads were aligned to the hg38 human reference genome using STAR with standard alignment parameters. Differential gene expression analysis was performed in R (version 4.5.1) using the *limma* package (^79^). Gene expression data were obtained from counts-per-million (CPM) normalized expression matrices, and entries corresponding to duplicate gene symbols were collapsed by summing their CPM values. Genes with CPM ≥ 1 in at least three samples within each stimulation condition were retained for analysis. Expression values were transformed as log₂(CPM + 1) before statistical modeling. Analyses were stratified by time point (Day 1, 6, and 12) and stimulation condition (acute or chronic), with each repeat RNA treatment (AluY, HERVK, HSATII, or LINE1-ORF1) compared against its corresponding GFP-transfected control. Differential expression was assessed using linear models fitted with *limma*, followed by empirical Bayes moderated t-tests with mean–variance trend adjustment (eBayes, trend = TRUE). P-values were adjusted for multiple testing using the Benjamini–Hochberg false discovery rate (FDR) procedure. Differentially expressed genes (DEGs) were defined as those with an adjusted p-value < 0.05 and an absolute log₂ fold change ≥ 1.

Gene set enrichment analysis (GSEA) was performed using the *fgsea* R package with gene sets obtained from the Molecular Signatures Database (MSigDB), including Hallmark pathways. Genes were ranked according to their *limma* empirical Bayes moderated t-statistics, with positive and negative statistics corresponding to increased and decreased expression relative to GFP controls, respectively. Enrichment was evaluated using normalized enrichment scores (NES) and Benjamini–Hochberg-adjusted p-values. Gene sets containing between 10 and 500 genes were included in the enrichment analysis. Positive and negative NES values indicated enrichment toward the upregulated and downregulated ends of the ranked gene list, respectively. Differential expression and pathway enrichment results were compared across repeat RNA treatments, stimulation conditions, and time points to identify shared and repeat-specific transcriptional programs.

## ACKNOWLEDGEMENTS

The authors thank all members of the Ting and Bod labs for their help, feedback, and discussion, as well as members of the Krantz Family Center for Cancer Research, especially the MGH Tumor Cartography Core. Thanks to K. Hung for helpful comments. We acknowledge upfront that ChatGPT (OpenAI) was used to assist with the nt, debugging, and refinement of R scripts for data analysis and visualization. All AI-assisted code was reviewed, modified as necessary, and validated by the authors, who take full responsibility for the accuracy and reproducibility of the analyses. Schematics and diagrams were made using BioRender.com and Adobe Illustrator. This work is dedicated to Dr. Deborah Silverman, PhD. We thank the patients and their families.

## Author contributions

Conceptualization: ELA, LB, DTT, MJA

Methodology: ELA, KO, CN, MJA, LB, DTT

Investigation: ELA, KO, RM, CN, MR, AP, BP, RM, AD

Visualization: ELA, JAB, LB, DTT, CN, MR, MJA

Funding acquisition: LB, DTT

Project administration: ELA, DTT, LB

Supervision: ELA, AD, CNW, LN, AM, GE, BDG, MVM, MJA, LB, DTT

Writing – original draft: ELA

Writing – review & editing: ELA, LB, DTT, MJA, KO, AD, JB

## DATA, CODE, AND MATERIALS AVAILABILITY

The sequencing datasets generated in this study will be deposited in the Gene Expression Omnibus (GEO) and made publicly available upon publication. Prior to publication, data are available from the corresponding authors upon reasonable request.

---

**Supplemental Figure 1.**
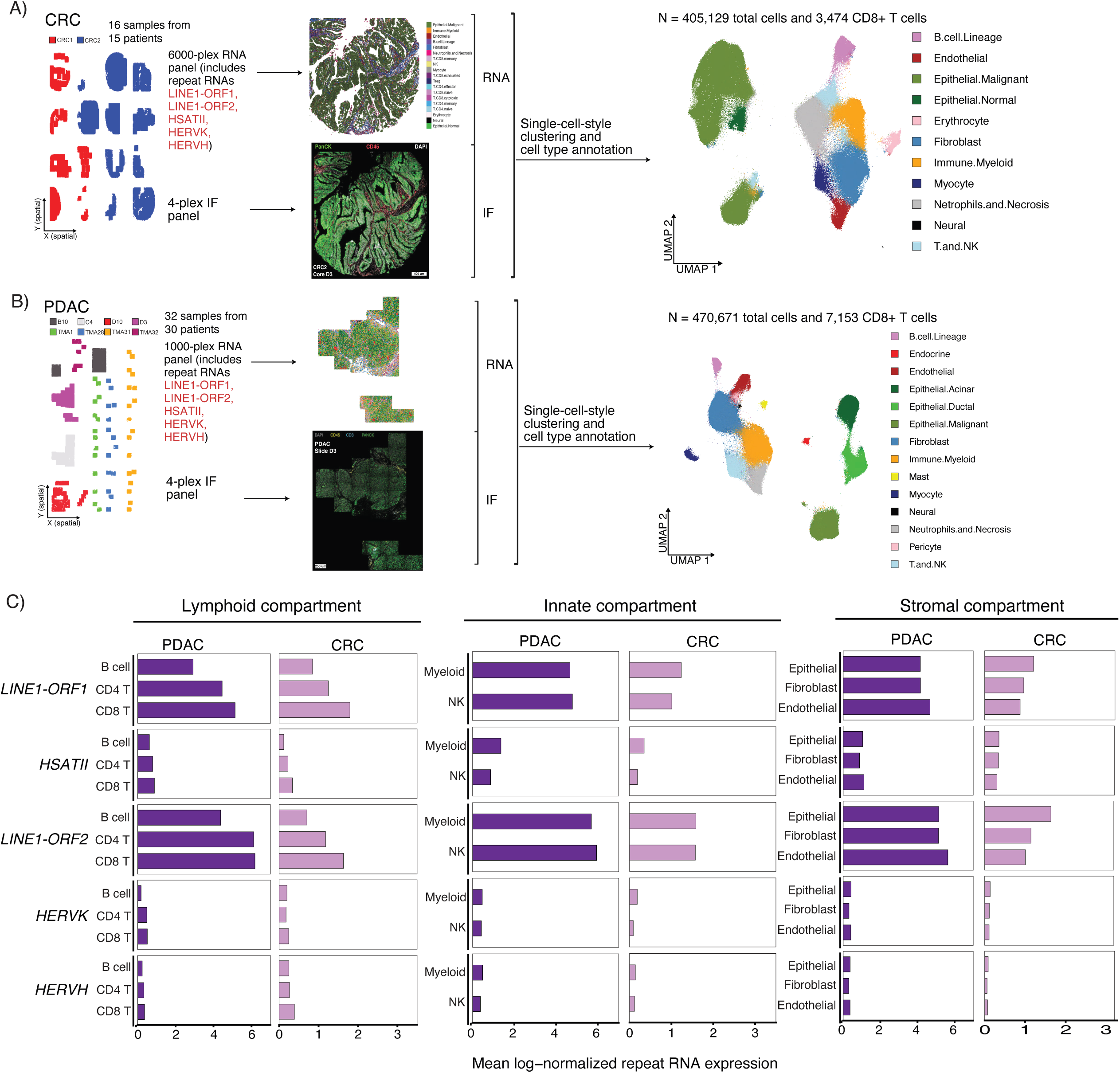
Spatial transcriptomics analysis of 2 datasets of cancer patients. **A-B)** Schematic of experimental design using Nanostring CosMx SMI in a total of 15 CRC patients (16 cores from 2 TMAs) **(A)** and 30 PDAC patients (32 cores from 8 tissue microarrays (TMAs)) **(B)**. Each TMA per cancer type is a different color. Custom repeat RNA probes were combined with either 1000 plex RNA panel (PDAC) or 6000 plex RNA panel (CRC). Uniform manifold approximation and projection (UMAP) plots showing a diversity of cell type annotations in each TME analyzed by CosMx SMI. **C)** Log normalized mean expression of each repeat RNA across cell types in each cancer patient cohort.

**Supplemental Figure 2.**
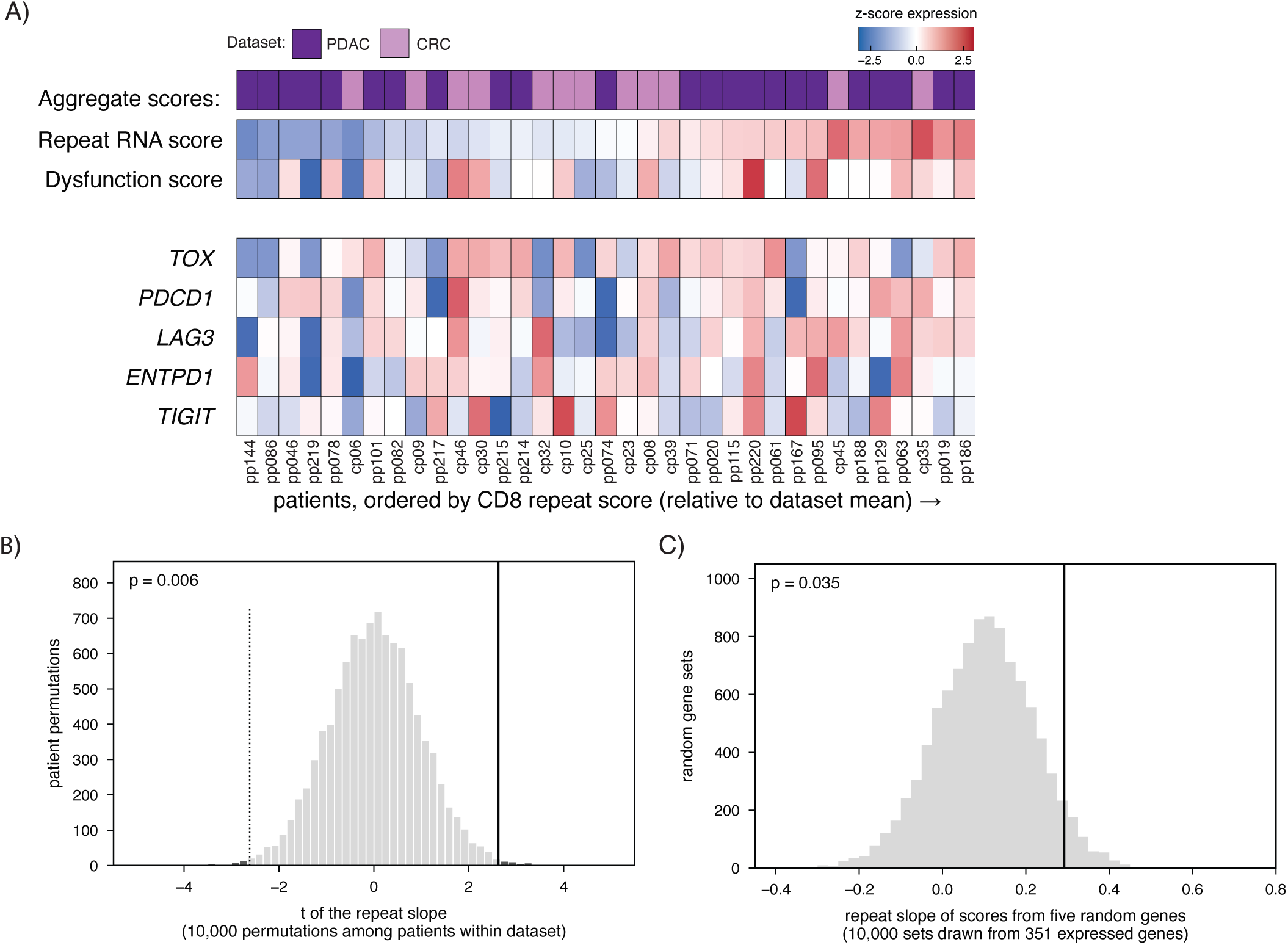
Patient-level association between repeat RNA and dysfunction signature across cancers. **A)** Expression of the five genes per patient (z within dataset), below rows for cohort, repeat content and the dysfunction score; patients from both cohorts ordered by repeat content relative to their dataset mean. Leaving out any single patient kept the slope positive (largest p = 0.042), and the slopes of the two datasets did not differ detectably (P = 0.74). **B)** Distribution of the slope t statistic (dysfunction score ∼ dataset + repeat content; 35 patients) over 10,000 patient permutations (repeat content shuffled among patients within each cohort). Solid line, observed t (2.62); dotted line, its negative; dark bars, permutations at least as extreme; two-sided patient-permutation P = 0.006 (t-test P = 0.013). **C)** Random-gene control: slope for 10,000 scores each built from five genes drawn at random from the other expressed genes (histogram; mean +0.10), with the observed slope marked; one-sided P = 0.035.

**Supplemental Figure 3.**
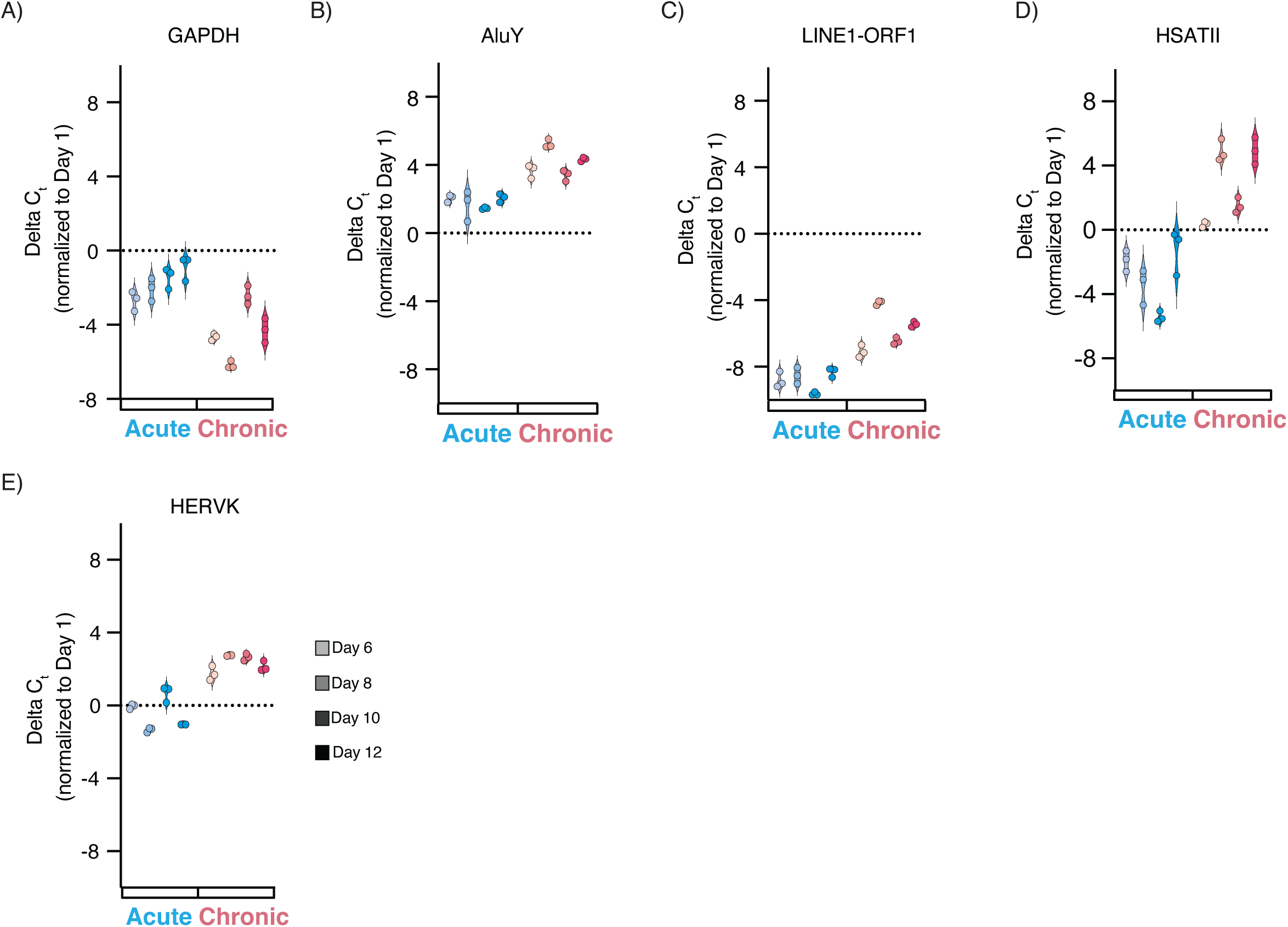
Delta C_t_ of repeat RNA expression in primary human CD8^+^ T cells. A-E) Representative delta C_t_ of *GAPDH* **(A),** *AluY* **(B)**, *LINE1-ORF1* **(C)**, *HSATII* **(D)**, and *HERVK* **(E)** expression during acute and chronic stimulation normalized to Day 1 via RT-qPCR. Each dot represents 1 technical replicate (n=3 replicates), and data shown are representative of 3 independent experiments. Statistical significance determined by paired student t-test.

**Supplemental Figure 4.**
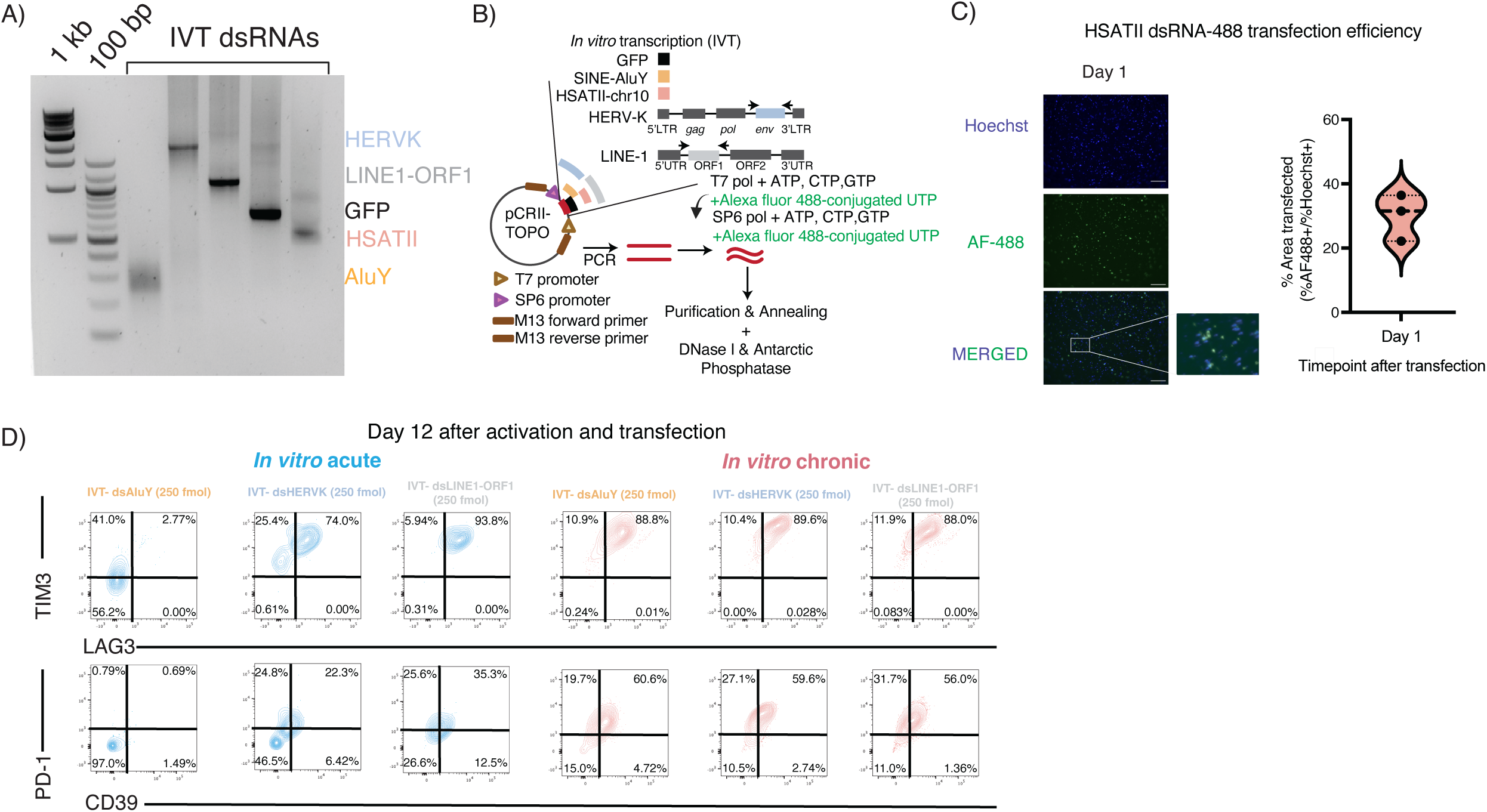
Single transfection of double-stranded RNA is effective in naive CD8^+^ T cells and induced “exhaustion-like” phenotype under both acute and chronic settings. **A)** PCR of double-stranded RNAs for repetitive elements *AluY, HERVK, HSATII,* and *LINE1-ORF1* and control *GFP*. **B)** Sense strand of IVT HSATII RNA was labeled with AF488-conjugated UTP then annealed with unlabeled antisense IVT HSATII RNA. Labeled dsHSATII were transfected into naive CD8^+^ T cells. **C)** RNA structure was determined by immunofluorescence staining with anti-AF488 at Day 1 after transfection. Scale bar, 20 μm. **D)** Representative flow cytometry data of TIM3^+^LAG3^+^ and PD-1^+^CD39^+^ at Day 12 *in vitro* acutely and chronically stimulated CD8^+^ T cells transfected by IVT-ds*AluY*, IVT-ds*HERVK*, or IVT-ds*LINE1-ORF1* at 250 fmol.

**Supplemental Figure 5.**
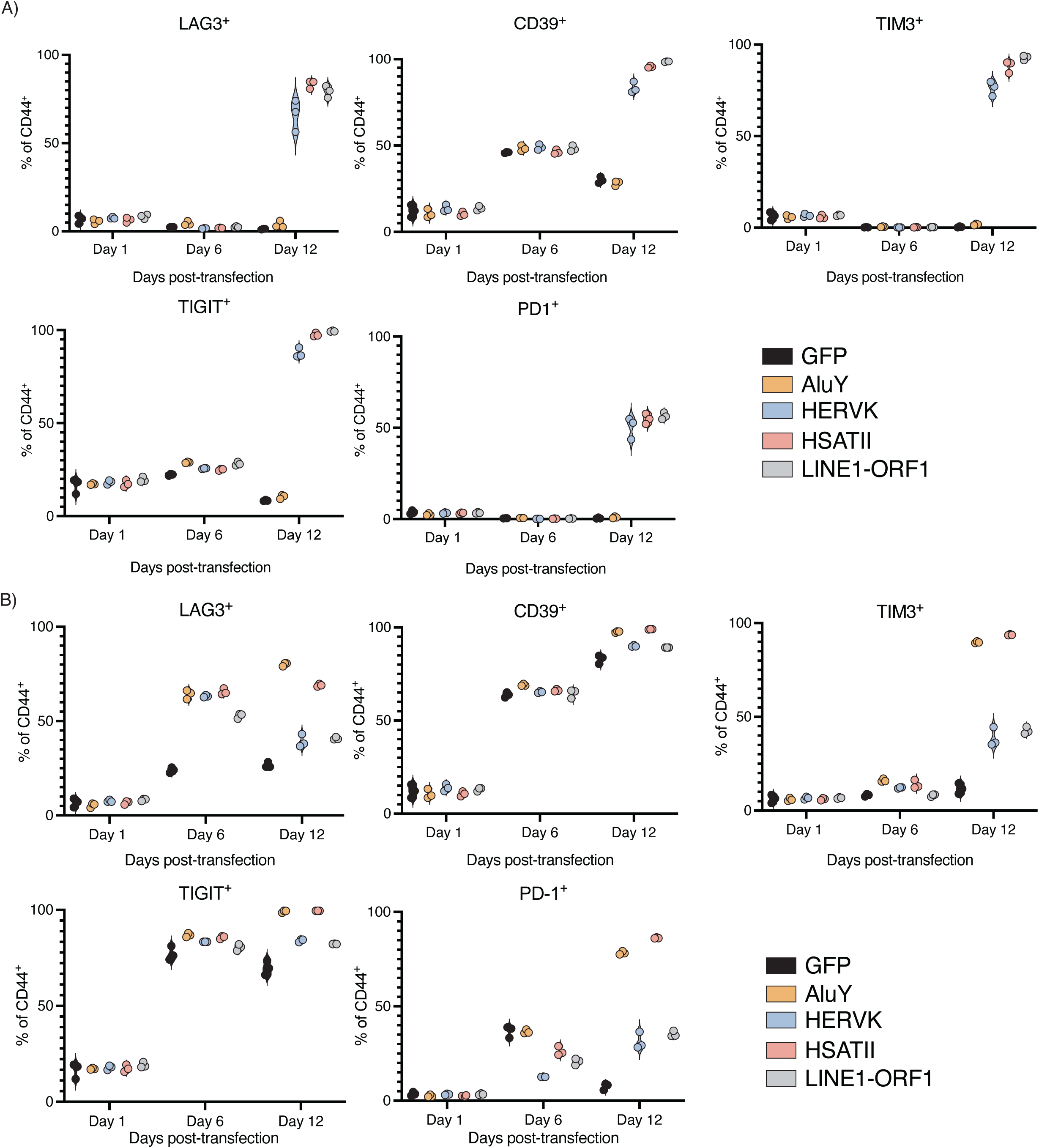
Repeat RNA transfection in primary naive CD8^+^ T cells triggers expression of markers of exhaustion-like phenotype under acute and chronic stimulation conditions. **A)** Flow cytometry of acutely stimulated CD8^+^ T cells transfected with *GFP, AluY, HERVK, HSATII,* and *LINE1-ORF1*. Quantification of % of CD44^+^ for LAG3, CD39, TIM3, TIGIT, and PD-1 at Day 1, 6, and 12 after transfection. **B)** Flow cytometry of chronically stimulated CD8^+^ T cells transfected with *GFP, AluY, HERVK, HSATII,* and *LINE1-ORF1*. Quantification of % of CD44^+^ for LAG3, CD39, TIM3, TIGIT, and PD1 at Day 1, 6, and 12 after transfection.

**Supplemental Figure 6.**
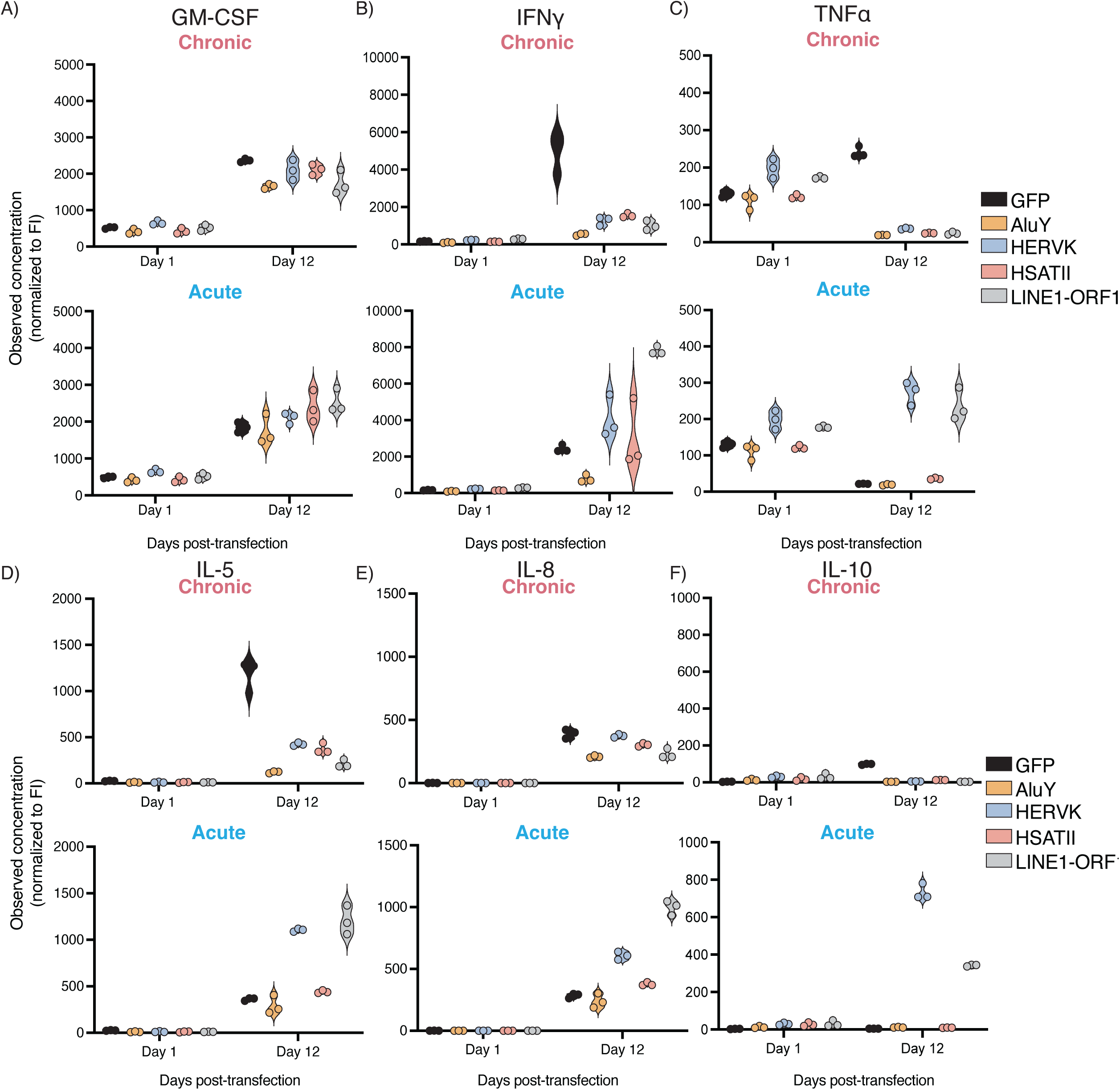
Repeat RNA transfection in primary naive CD8^+^ T cells triggers expression of cytokines under acute and chronic stimulation conditions. **A-F)** Observed concentration normalized to fluorescence intensity (FI) for cytokines GM-CSF **(A)**, IFNγ **(B)**, TNFα **(C)**, IL-5 **(D)**, IL-8 **(E)**, and IL-10 **(F)** at Day 1 and Day 12 following transfection by *GFP, AluY, HERVK, HSATII,* and *LINE1-ORF1* under both chronic **(top)** and acute **(bottom)** stimulation conditions.

**Supplemental Figure 7.**
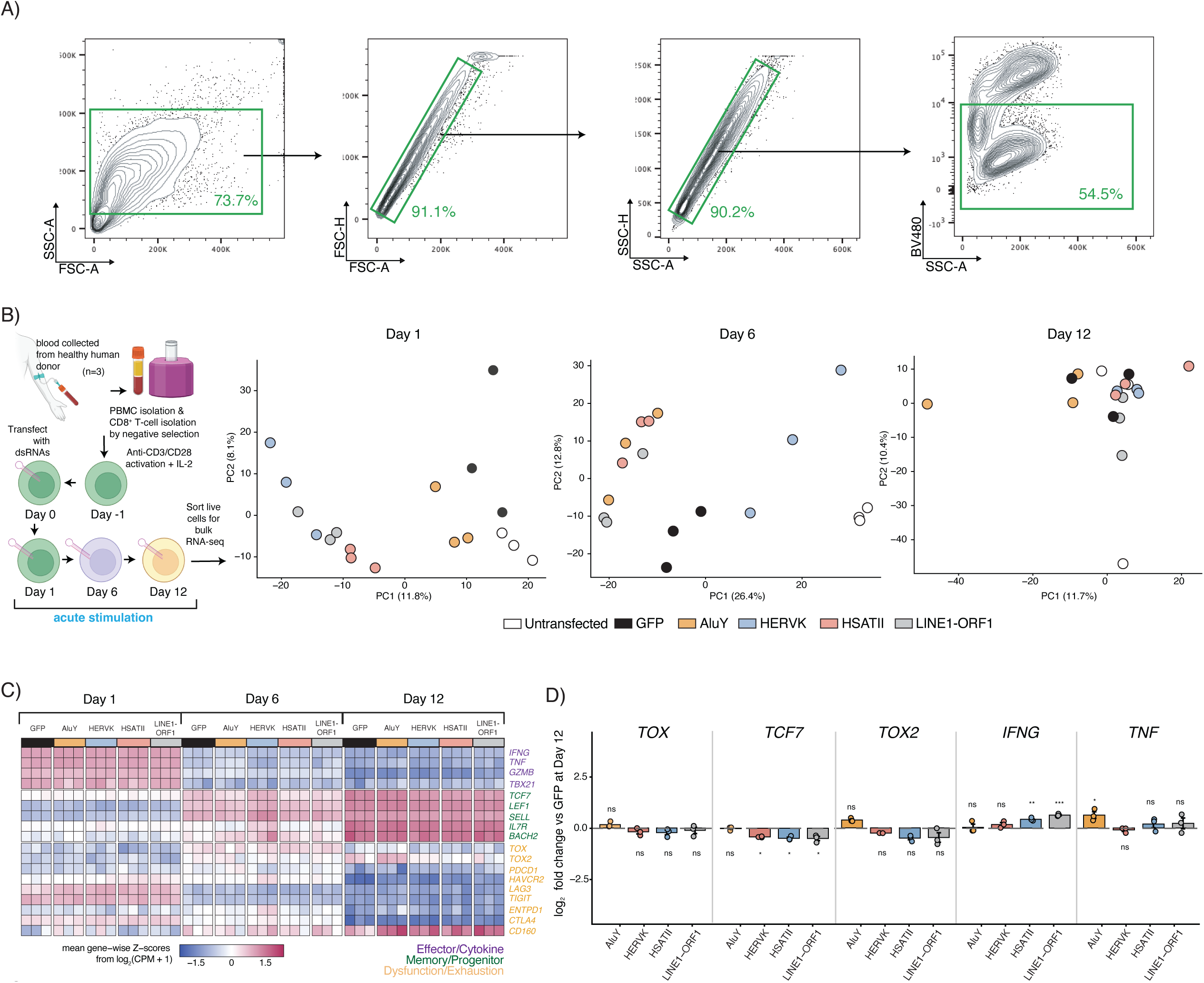
Double-stranded repeat RNAs promote converging transcriptional programs during *in vitro* acute stimulation. **A)** Gating strategy for sorting live CD8+ T cells for RNA-seq. **B)** Schematic diagram of PBMC and CD8⁺ T cell isolation from healthy human donors. Activation via anti-CD3/CD28 T cell activator and human IL-2 stimulation followed by either transfection with dsRNAs of repetitive element or GFP or no transfection. Acute stimulation was maintained with Tcell expansion medium and passaging every two days. Live cells were sorted and collected for bulk RNA-seq on Day 1, 6, and 12. PCA of RNA-seq on primary CD8⁺ T cells at Day 1, Day 6, and Day 12 after repeat RNA transfection under chronic stimulation.**C)** Temporal transcriptional programs associated with CD8⁺ T-cell state following repeat RNA exposure. Heatmap showing expression of genes associated with effector/cytokine, memory/progenitor, and dysfunction programs in CD8⁺ T cells at Days 1, 6, and 12 following transfection with GFP control or the repeat RNAs *AluY, HERVK, HSATII,* and *LINE1-ORF1*. Cells were cultured under the indicated stimulation condition, with biological replicates shown within each treatment. Expression values were calculated as log₂(CPM + 1) and standardized independently for each gene across samples to generate gene-wise Z-scores; replicate values are displayed individually within each treatment. Genes were grouped into effector/cytokine (*IFNG, TNF, GZMB, TBX21*), memory/progenitor (*TCF7, LEF1, SELL, IL7R, BACH2*), and dysfunction (*TOX, TOX2, PDCD1, HAVCR2, LAG3, TIGIT, ENTPD1, CTLA4, CD160*) programs. Red indicates expression above the gene-specific mean and blue indicates expression below the gene-specific mean (scale capped at Z = ±1.5). Highlighted genes denote representative markers emphasized for each transcriptional program. **D)** Repeat RNA-dependent transcriptional changes in CD8⁺ T-cell state-associated genes at Day 12. Expression of *TCF7, TOX2, IFNG, TNF,* and *TOX* in CD8⁺ T cells at Day 12 following transfection with *AluY, HERVK, HSATII,* or *LINE1-ORF1*. Values are shown as log₂ fold change relative to the matched GFP-transfected control, with the dashed horizontal line indicating no change relative to *GFP*. Bars represent the mean and individual points represent biological replicates (n = 3); error bars indicate SEM. Positive values indicate increased expression and negative values indicate decreased expression relative to GFP. Statistical significance was determined for each repeat RNA relative to matched GFP controls, with multiple-testing correction applied. ns, not significant; *P.adj < 0.05; **P.adj < 0.01.

**Supplemental Figure 8.**
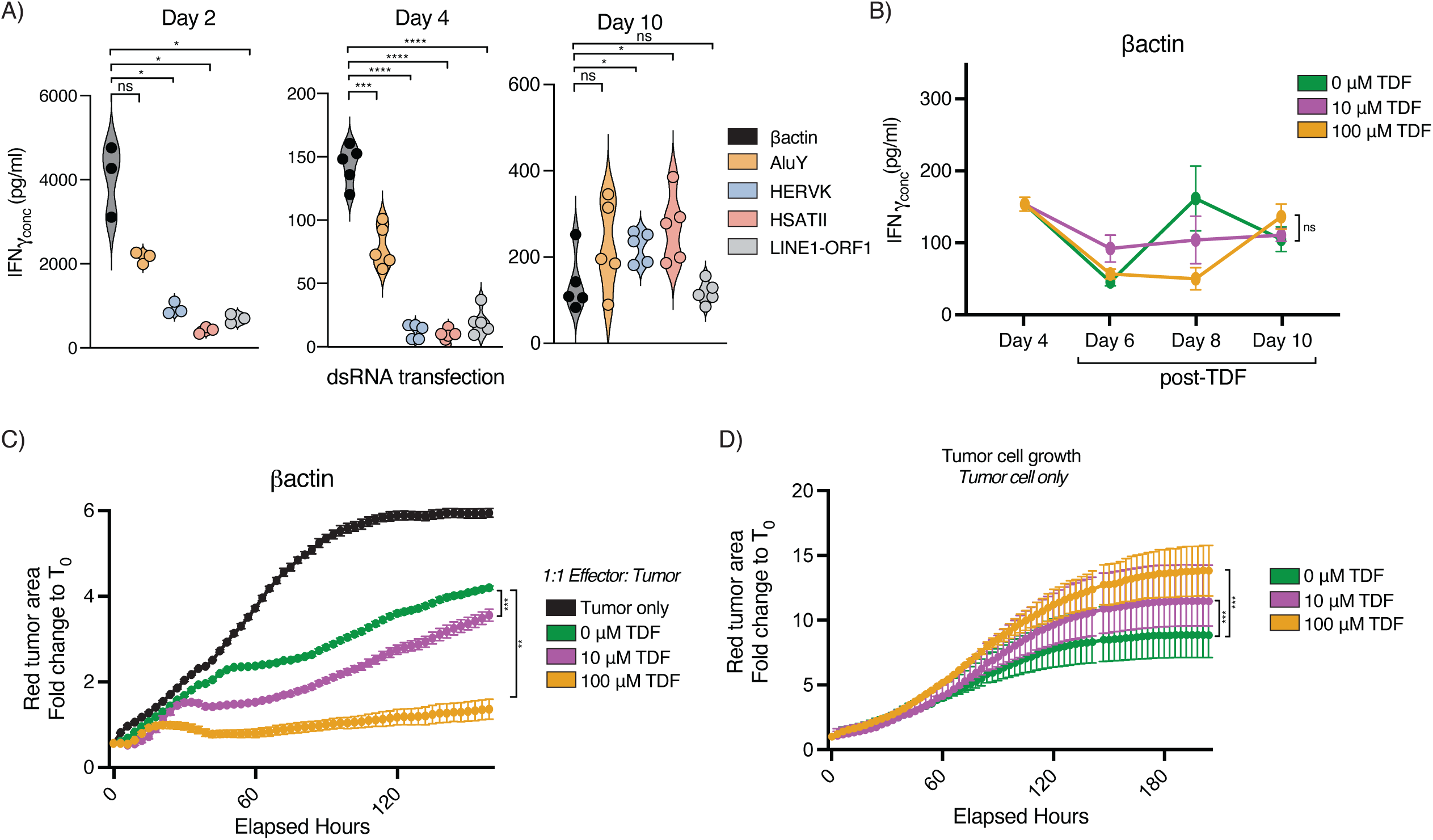
Effects of reverse transciption on anti-B7-H3 CAR CD8^+^ T cells IFNγ production and PDAC cell killing. A) IFN-γ concentrations in supernatants collected on Days 2, 4, 6, 8, and 10 following transfection with β-actin, AluY, HERVK, HSATII, or LINE1-ORF1 IVT-dsRNAs. IFN-γ concentrations were determined by ELISA. Violin plots show the distribution of technical replicate measurements for each condition. Statistical comparisons were performed between β-actin and each repeat RNA at the corresponding time point. B) Longitudinal IFN-γ secretion following TDF treatment in CAR CD8⁺ T cells transfected with βactin IVT-dsRNA. IFN-γ concentrations were measured on Day 4 before TDF administration and on Days 6, 8, and 10 following treatment with 0, 10, or 100 µM TDF. Lines represent mean IFNγ concentrations, with error bars indicating variability among replicate wells. Statistical comparisons were performed between 0 µM and the corresponding 10 or 100 µM TDF conditions at each post-treatment time point. C) Effect of TDF treatment on CAR T-cell-mediated tumor killing. Repeat RNA-transfected CAR CD8⁺ T cells were treated with 0, 10, or 100 µM TDF before co-culture with PDAC cells at a 1:1 effector-to-tumor ratio. Tumor growth was quantified by Incucyte imaging as fold change in red fluorescent tumor area relative to T0. D) Effect of TDF treatment on tumor cell growth. PDAC cells were treated with 0, 10, or 100 µM TDF. Tumor growth was quantified by Incucyte imaging as fold change in red fluorescent tumor area relative to T0. For panels B-D, measurements represent technical replicate wells from a single biological experiment. Exploratory comparisons were performed using two-way ANOVA with mixed-effects correction. Statistical significance is indicated as ns, not significant; *P < 0.05; **P < 0.01; ***P < 0.001; ****P < 0.0001.

